# Integrating deep learning models into MorphoGraphX for cell segmentation and quantitative tissue analysis

**DOI:** 10.64898/2026.12.18.775307

**Authors:** Nicola Trozzi, Gerrit T.S. Beemster, Brendan Lane, Mateusz Majda, Richard S. Smith

**Author notes:** Corresponding authors (M.M.); (R.S.S.).

## Abstract

Understanding how tissues develop requires measuring the size, shape, and arrangement of individual cells. Finding where one cell ends and the next begins in microscope images is often the most time-consuming step, and convolutional neural network (CNN) models can help find these cell boundaries. Using models from different research groups typically requires installing and learning separate software packages, then exporting the data for downstream quantification. Here we present MX-CNN, an add-on for MorphoGraphX that lets researchers run compatible CNN models from many sources within a framework where they can be directly used for quantification. Cell boundary predictions can be turned into cell outlines, checked and corrected against the original images, and quantified into meaningful measurements, such as cell size and shape. The public models we tested closely reproduced their released outputs in MX-CNN, matching cell outlines and volume estimates from published benchmarks. We also present a 2D cell boundary model trained on cleared leaves, leaf surface imprints, and confocal sections. It detects both bright and dark cell walls in images with uneven contrast, including brightfield, differential interference contrast (DIC), and scanning electron microscopy. By connecting model inference, segmentation, interactive curation, and quantification in one environment, MX-CNN makes published and locally trained CNNs directly usable for quantitative analysis of developing tissues.

## Introduction

To understand how plant tissues develop their shape, we need to measure individual cell size and shape, and their arrangement within the tissue. Identifying each cell in an image, a step called segmentation, lets us measure cell area, volume, shape, and fluorescence levels of marker lines inside cells to quantify gene expression. Crowded walls, curved organs, and faint or discontinuous signals can make cell boundaries hard to see. Convolutional neural networks (CNNs) can be trained from annotated images to identify likely cell walls and other features such as cell nuclei. The most widely used architecture for this task is the U-Net, which has been used for both two-dimensional (2D) and three-dimensional (3D) microscopy images (Ronneberger et al., 2015; Çiçek et al., 2016). Workflows use these cell wall predictions to segment individual cells (Eschweiler et al., 2019; Wolny et al., 2020; Wolny, 2026).

A common workflow is a CNN boundary prediction model (Eschweiler et al., 2019; Wolny et al., 2020; Wolny, 2026) that runs inference on an image to produce a probability map of where cell walls are likely to be. This prediction step is called semantic segmentation, where the voxels in the image are classified as cell wall or not. This probability map is then used to identify objects in the image, i.e., cells or nuclei, typically with a watershed algorithm of some kind. This step is called instance segmentation, where the objects in the image, cells or nuclei, are identified and given labels for visualization, correction, and quantification. Thus, the general workflow is (Figure 1):

**Figure 1.**
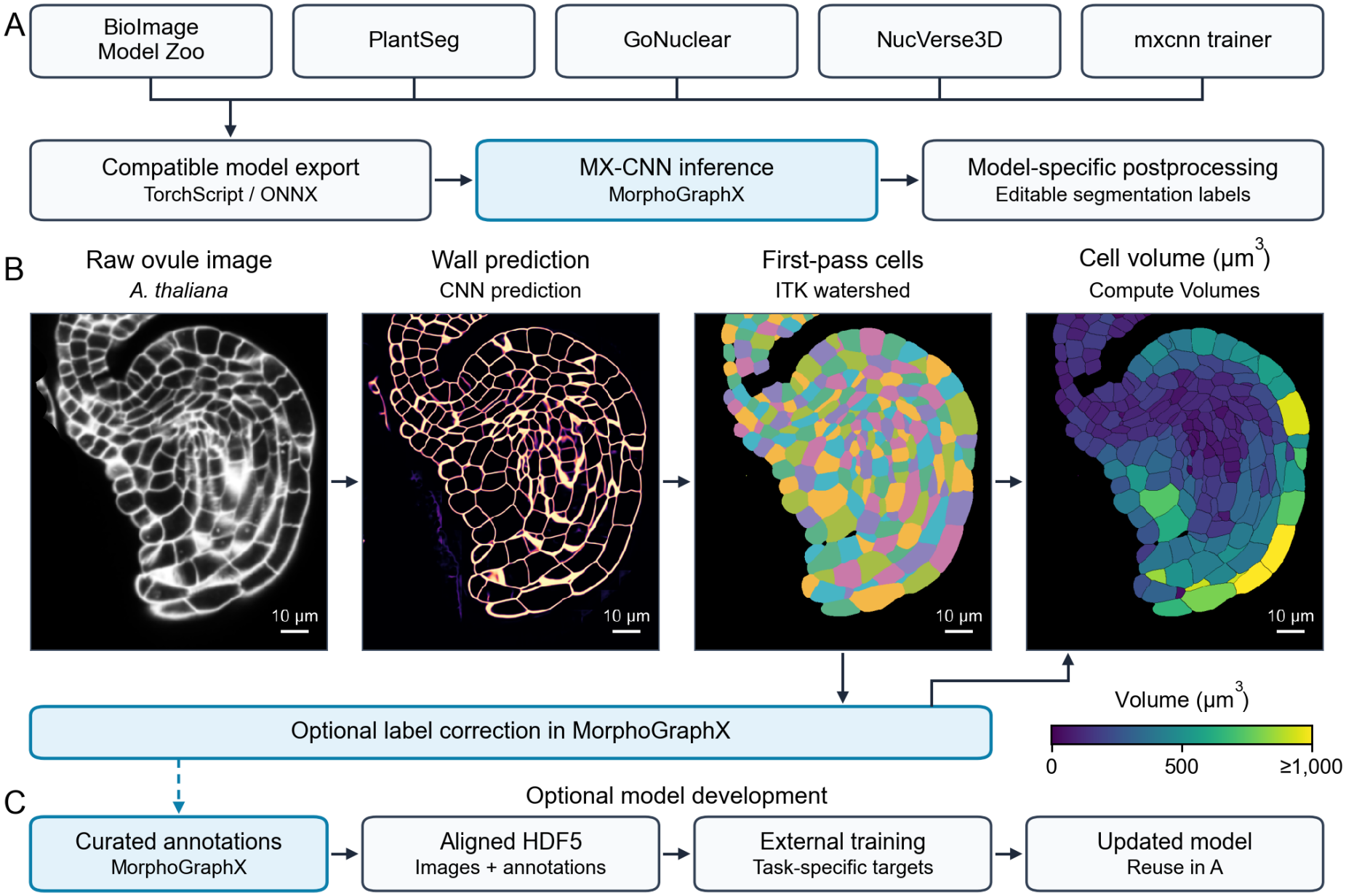
MX-CNN connects inference, segmentation and quantification. **(A)** TorchScript or Open Neural Network Exchange (ONNX) models from the BioImage Model Zoo, PlantSeg, GoNuclear, NucVerse3D, or the companion mxcnn trainer run through MX-CNN. Model-specific pipelines turn their predictions into editable segmentation labels. The interface supports two-dimensional (2D), three-dimensional (3D), slice-wise, and multichannel prediction. **(B)** For the public *Arabidopsis thaliana* ovule N_511 (BioImage Archive S-BIAD1392), we predicted cell walls with a convolutional neural network (CNN), segmented cells with Insight Toolkit (ITK) watershed, and measured their volumes with Compute Volumes in MorphoGraphX (Methods). Watershed segmentation yielded 1,283 cell labels after removal of the largest segment as background. Compute Volumes exported their physical volumes using nominal voxel spacing of 0.150, 0.150 and 0.235 µm in x, y and z across all 260 sections. All panels show identical coordinates at zero-based z = 108. Scale bars, 10 µm. Distinct colors identify individual cells in the label map. In the final panel, color shows the volume of each segmented cell within the image stack. Thin outlines mark the cell boundaries. The upper color limit applies only to the display. Users can inspect each measured cell and edit its outline in MorphoGraphX. We evaluated six other ovule volumes (Figure 4). **(C)** For model development, users can exchange aligned images and curated annotations with external training tools through Hierarchical Data Format version 5 (HDF5). Cell-instance annotations provide boundary or distance targets with optional loss exclusion. Whole-sample masks define foreground and background. Users can run compatible trained models as shown in A. See also Table S2 and Methods.

CNN inference (semantic segmentation) → Instance segmentation → Quantification.

Many software packages specialize in one or more aspects of this process. For example, ilastik focuses on semantic and instance segmentation (Berg et al., 2019), whereas MorphoLibJ focuses on instance segmentation and quantification (Legland et al., 2016). The CNN itself may be specialized for a particular instance segmentation algorithm. For example, Eschweiler et al. (2019) include an output channel from the CNN to produce seeds for the watershed, in addition to the boundary prediction. The CNN in Cellpose (Stringer et al., 2021) produces flows for each axis combined with a mask, cell or not, which can often improve instance segmentation in areas where the boundary is very weak and may have holes. Other similar methods are NucVerse3D (Vergara et al., 2026), which uses center vectors, or StarDist (Schmidt et al., 2018), which uses radial distances. Python-based platforms such as ZeroCostDL4Mic (von Chamier et al., 2021), DL4MicEverywhere (Hidalgo-Cenalmor et al., 2024), and BiaPy (Franco-Barranco et al., 2025) facilitate model training and BioImage Model Zoo sharing (Ouyang et al., 2022), while viewer ecosystems such as napari (Chiu et al., 2022) host plugins for specialist networks and interactive tools like µSAM (Archit et al., 2025). However, users still face separate Python environments and must export segmentations for 3D tissue-mesh curation and quantitative morphogenesis analysis.

MorphoGraphX (MGX) provides an image processing environment that has been focused on the latter two steps of the process, instance segmentation and downstream quantification. It brings together the visualization of microscopy image stacks, instance segmentation into cell labels and the tools to correct and curate cellular segmentations. These labels can be turned into tissue meshes for diverse geometric and spatial analyses, including cell size and shape, neighbor relations, time-lapse growth analysis, and gene expression via fluorescence marker lines (Barbier de Reuille et al., 2015; Strauss et al., 2022). Here, we present MX-CNN, an add-on that adds semantic segmentation via CNNs to MorphoGraphX (and MorphoDynamX), enabling the complete image analysis pipeline to be run in a single software environment. MX-CNN provides various models for plant cell walls and nuclei, targeted at different microscopy methods, in 2D and 3D. In addition to the models shipped with MX-CNN, the add-on also accepts compatible image-to-image CNNs traced to TorchScript (model + weights) or saved in the Open Neural Network Exchange (ONNX) format. This provides access from within MorphoGraphX to many published models, such as those available from the BioImage Model Zoo (www.bioimage.io), where MorphoGraphX is now a community partner.

## Results

### MX-CNN design and workflow

MX-CNN provides a common interface that enables users to run networks, a process called inference, from different sources without requiring the original software on which the models were trained. The add-on can run 2D or 3D networks, and also run 2D networks slice by slice on a full 3D image stack. MX-CNN compiles identically for MorphoGraphX and its closely related research platform MorphoDynamX, which share the same C++ stack and plugin architecture, so analyses run in either host execute the same inference engine.

MX-CNN is written entirely in C++ and uses a plugin interface for different inference providers. Currently two providers are implemented: LibTorch for PyTorch models traced to TorchScript, and ONNX Runtime for the Open Neural Network Exchange (ONNX) format (see Key resources table). Models in these formats store both the network architecture (computation graph) and the trained weights, and can therefore run standalone without requiring the original training software. Additional providers, such as TensorFlow/Keras, can be compiled as shared objects and loaded via the standard MorphoGraphX plugin interface, although conversion of TensorFlow/Keras models to ONNX is generally straightforward. Inference can run on a CUDA graphics processing unit (GPU) or the central processing unit (CPU). Models with multiple outputs can expose channels representing distinct features, including tissue foreground, cellular boundaries, seeds, nuclear structures, or flows/gradients. Predictions are placed into the MGX stack for visualization and can be processed to produce instance segmentation (labels) for mesh extraction and quantitative analysis.

Trained models are often shared as bare files, separate from the information needed to use them. For example, most CNNs are sensitive to the voxel size the networks were trained with. This can require up/down sampling of input images to produce the best results. Although both TorchScript and ONNX files allow writing additional metadata to internal dictionaries, there is no community standard for these data. To address this, MX-CNN embeds BioImage.IO-compatible metadata directly inside TorchScript and ONNX files, encoding model description, citation, author, license, input and output specifications, training provenance and training voxel sizes. The model chooser displays these records before a model is loaded, and a built-in process (Stack/CNN/Model Metadata) lets users inspect or edit metadata without retraining or re-exporting, as well as import and export BioImage Model Zoo packages directly. Traced export files from the accompanying mxcnn Python training software automatically include these records and the complete training parameters.

Predictions (semantic segmentations) remain intermediate data. The user can inspect them before choosing a built-in, model-specific postprocessing pipeline that creates labels, and can then examine and correct those labels before performing measurements. Predictions become labels through postprocessing matched to the layout of the network output. Each MX-CNN segmentation process can run inference and postprocessing in one step and retain the prediction for inspection or reuse (Table 1). Boundary predictions can be smoothed for Insight Toolkit (ITK) morphological watershed segmentation or passed to the PlantSeg route, which combines an ITK distance-transform watershed with the generalized algorithm for signed graph partitioning (GASP) (Wolny et al., 2020; Bailoni et al., 2022). The built-in GoNuclear pipelines can segment the nuclear-envelope or nuclear-center channel of a two-channel model (Vijayan et al., 2024). Flow-field outputs can be processed by Cellpose-style gradient-flow tracking (Stringer et al., 2021) or NucVerse3D center-vector tracking (Vergara et al., 2026). The NucVerse3D route includes preprocessing for shading correction and deconvolution. Each process lists the built-in models with compatible outputs. An optional package supplies additional PlantSeg models. The full complement of NucVerse3D models is also available in a separate package.

**Table 1.** Model sources and segmentation pipelines in MX-CNN. Each process supports specific model output layouts. The listed processes also accept user-supplied TorchScript or Open Neural Network Exchange models with compatible outputs. The labels 2D and 3D indicate two and three dimensions, respectively. ITK denotes the Insight Toolkit and GASP denotes the generalized algorithm for signed graph partitioning. Process names omit the Stack/CNN/ prefix. MX-CNN provides built-in segmentation processes and supports optional model packages (see Table S1 for the filenames of the models we tested)

| Network output | MX-CNN process | Models and collections (source) |
|---|---|---|
| Cell-wall (boundary) probability | Segment Cells/ITK Watershed; Segment Cells/GASP | 2D and 3D boundary models trained with mxcnn (this study); 3D Ovule Wall and 3D Combined Plant Wall (pytorch-3dunet; Wolny et al., 2020); PlantSeg model collection (optional package) |
| Tissue foreground, seed and boundary channels | CNN Prediction with channel selection | 3D Meristem Multiclass (Eschweiler et al., 2019) |
| Nuclear foreground | CNN Prediction; Segment Nuclei/GoNuclear Center | 3D Nuclei models (Vijayan et al., 2024; mxcnn, this study) |
| Nuclear center and envelope (two channels) | Segment Nuclei/GoNuclear Boundary; Segment Nuclei/GoNuclear Center | GoNuclear PlantSeg nuclei models (Vijayan et al., 2024); mxcnn two-channel nuclei models |
| Cell or nucleus probability with flow field | Segment Cells/Gradient Flow; Segment Nuclei/Gradient Flow | Gradient-flow cell and nuclei models (mxcnn, this study) |
| Nucleus probability with center vectors | Segment Nuclei/Gradient Field | GradientField model (mxcnn, this study); NucVerse3D models ported from Keras (Vergara et al., 2026; optional package) |
| Whole-sample foreground | CNN Prediction | 3D Sample Mask (Mask and MaskLight; mxcnn, this study) |

With the companion training software mxcnn, training runs outside MGX in Python. Users can export data for training and load the resulting models back into MGX. Model training data are standardized around Hierarchical Data Format version 5 (HDF5) files that are able to store multiple microscopy image channels, such as the raw images and their labels representing the ground truth. Annotations such as voxel sizes can also be stored in the files. Because the training software supports a range of data augmentation transforms (flipping, rotations, scaling, non-rigid deformation), ground-truth targets such as cell boundaries, masks or cell gradients/flows are generated on the fly from the instance labels, with the possibility of loss exclusion for unannotated regions.

Networks trained with mxcnn are exported to TorchScript or ONNX with their training provenance, parameters and voxel size embedded, and can then be loaded into MX-CNN.

### MX-CNN runs externally trained models and closely matches their released prediction patterns

We first tested TorchScript inference in MGX. A C++ LibTorch inference engine was developed and used to process overlapping patches from 2D and 3D images. Predictions from the CNN were blended before being stored in the MGX stack, where individual output channels could be selected for subsequent processing. In addition to full 3D inference, MX-CNN can run a 2D network on each slice of a 3D image stack (Figure 1 and Table S2).

We tested the MX-CNN inference engine on five public models from the BioImage Model Zoo (www.bioimage.io). We ran each model through MX-CNN with its released weights and test input, then compared the predictions with the released outputs from its original software workflow. Together, these models covered fluorescence microscopy, plant confocal imaging, live and fixed mouse-embryo imaging, and volume scanning electron microscopy (SEM). For all five models, we aligned the y axes of the input and output arrays to match the storage conventions. For the two mouse-embryo models, we also applied the specified input intensity scaling. The adaptations preserved the released images and trained weights (Methods and Table S2). After scaling each output to its own intensity range, the MX-CNN predictions in MorphoDynamX correlated with the released outputs at Pearson *r* ≈ 1.00 for the 2D models and *r* = 0.98–1.00 for the 3D models (Figure S1 and Table S2).

In the optical images, the plant models detected cell walls in the apical stem and lateral root, and the mouse models detected membranes in the live embryo and nuclei in the fixed sample (Figure 2A–H).

**Figure 2.**
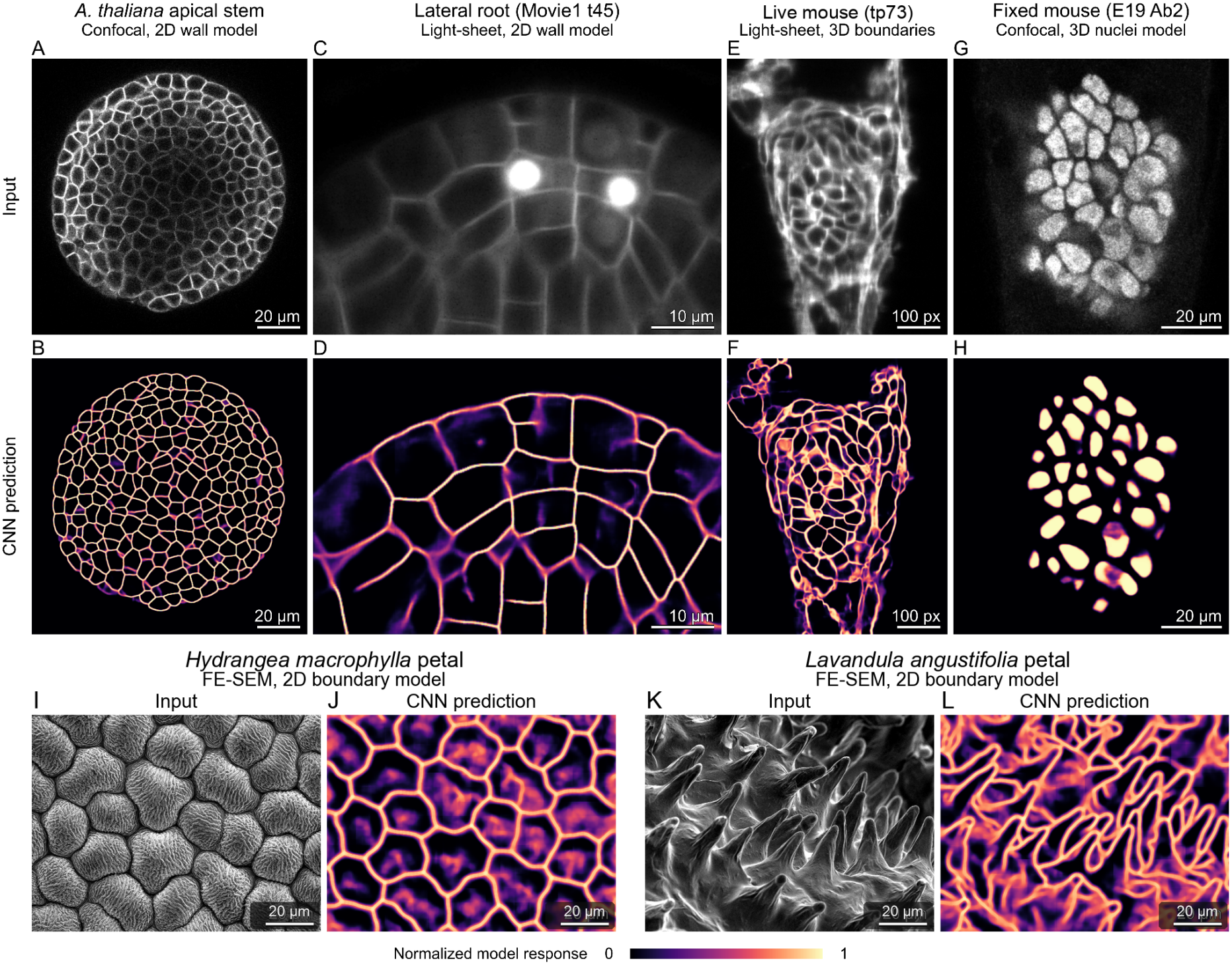
MX-CNN predictions across optical and scanning electron microscopy (SEM). Inputs are paired with convolutional neural network (CNN) responses. **(A, B)** *Arabidopsis thaliana* apical-stem confocal image and two-dimensional (2D) wall response. **(C, D)** Light-sheet lateral-root primordium Movie1_t00045_crop and 2D wall response. **(E, F)** Live-mouse-embryo membranes, tp73, and three-dimensional (3D) cell-boundary response. **(G, H)** Fixed-mouse sample E19_Ab2 and 3D nucleus-foreground response. **(I, J)** *Hydrangea macrophylla* petal field-emission SEM (FE-SEM) and 2D Boundary response. **(K, L)** *Lavandula angustifolia* petal FE-SEM and surface-contour response from the same Boundaries2d.pt model. Optical panels show single planes and matched crops. SEM panels show complete fields without instrument footers. We used the released model weights unchanged. Responses are displayed without smoothing, sharpening, thresholding or manual correction. Colors show normalized model responses. The optical scale uses the minimum and maximum of each complete output channel, and the SEM scale uses the saved unsigned 16-bit range. Scale bars are 20 µm in A–B, 10 µm in C–D, 100 source pixels in E–F and 20 µm in G–H and I–L. The tp73 source lacks physical calibration. We compared the apical-stem prediction with the released output on a 512 × 512-pixel reference image (Pearson *r* ≈ 1.00). The lateral-root comparison used an independent forward pass on a separate 320 × 320-pixel crop from the same stack (z = 50, *r* ≈ 1.00). The mouse comparisons used the released outputs for separate 32 × 128 × 128-voxel test volumes, with *r* = 0.99 for live-mouse boundaries and *r* ≈ 1.00 for fixed-mouse nuclei. We assessed these and additional SEM fields qualitatively (Figures S9 and S10). Mouse and SEM images are from Bondarenko (2022) and Takehara et al. (2019), respectively, under Creative Commons Attribution 4.0 (CC BY 4.0). Model sources, selection criteria, processing and calibration are described in Methods.

### TorchScript and ONNX exports give similar predictions

We compared TorchScript and ONNX exports of two models we trained, the 2D Boundary model and the 3D Confocal Boundary model. On fixed synthetic inputs, the correlation between predictions from the two formats was approximately 1.00 for each model (Table S2).

### Training with partially labeled images

We also tested how loss exclusion affected models trained with partial labels. Two otherwise identical 3D boundary networks were trained from automatically generated labels in one N_590 ovule volume, with loss exclusion either disabled or enabled, and were then applied without retraining to four external *A. thaliana* floral-meristem volumes (FM6, Kar et al., 2022). Median threshold-free boundary average precision (AP) was 0.35 with loss exclusion and 0.34 without it. Boundary F1 is the harmonic mean of boundary precision and recall. Median maximum boundary F1 was 0.46 in both runs. At thresholds transferred from N_590, exclusion increased median precision (0.30 versus 0.23) and reduced median recall (0.37 versus 0.77). Median F1 was 0.32 with exclusion and 0.36 without it. The comparison used one training run per condition (Figure S6 and Table S6). In practice, loss exclusion can thus increase boundary precision on densely annotated test images, although it often results in a less clean background.

### A 3D mask collection provides training targets for whole-sample segmentation

Alongside inference and measurement, MX-CNN supports the transfer of annotated microscopy data from MGX to external CNN-training pipelines. We therefore assembled 49 3D confocal image-mask pairs for training CNNs to distinguish the complete imaged specimen from the surrounding background. The collection contains 25 cotyledons, 11 sepals, two flowers, two leaves, two roots, two seedlings, two shoot meristems, one gynoecium, one ovule and one radicle (Table S3). Each sample is stored as a co-registered image and binary mask within a single HDF5 file (Figure S3). This resource is separate from the data used to train the lightweight 3D Sample Mask model (MaskLight) demonstrated here.

Cell-instance labels can be used to derive boundary or distance targets. Whole-sample masks distinguish the specimen from the surrounding background. A loss-exclusion mask marks voxels to omit from the training loss. The annotated 2D image collection includes leaf images, epidermal imprints and confocal sections used for model development (Methods and Data and code availability).

### The 3D Boundary model best predicted cell walls in the floral-meristem time series

We compared predictions from three 3D boundary models with reference cell labels from the *A. thaliana* floral meristem FM6 (Kar et al., 2022). These volumes were separate from those used to train the 3D Boundary model. At all four time points in the same floral meristem, the 3D Boundary model predicted cell walls more accurately than the other two models. Median volume-level boundary AP was 0.64 for the 3D Boundary model, 0.59 for the 3D Confocal Boundary model and 0.58 for the public PlantSeg ovule model. Median maximum boundary F1 was 0.61, 0.58 and 0.58, respectively (Figure S5 and Table S5). We used model-specific preprocessing. With whole-volume Z-score normalization for PlantSeg, the model rankings stayed the same at every time point (Methods).

### BoundariesLight ran faster and used less memory than Boundaries, with slightly lower boundary scores

We compared the boundary scores and inference costs of BoundariesLight, a 3D attention U-Net with 3.86 million parameters, and Boundaries, the 3D Boundary model with 15.4 million parameters. In the same four-volume floral-meristem comparison, median boundary AP was 0.61 for BoundariesLight, 0.64 for Boundaries and 0.58 for PlantSeg. Median maximum boundary F1 was 0.59, 0.61 and 0.58, respectively (Figure S7 and Table S7). BoundariesLight and Boundaries ran on 64^3^ patches without physical resampling for these accuracy tests. The MX-CNN model package also distributes multiscale 3D boundary networks trained at ∼0.5 µm and ∼0.25 µm voxel spacing (BoundariesFine) alongside BoundariesLight, while the evaluated 15.4-million-parameter attention U-Net is included in the companion Zenodo deposit (Methods).

On the RTX 4090 with 128^3^-voxel patches, median inference time per patch was 46.1 ms for BoundariesLight and 95.7 ms for Boundaries. Peak allocated GPU memory for one patch was 1,174.8 and 2,372.3 mebibytes (MiB), respectively (Table S8). These patch timings exclude model loading, data transfer and application overhead.

### Boundary predictions in full 2D images and 3D volumes

To check for overfitting of our 2D Boundary model (Boundaries2d, trained on cleared leaves, epidermal imprints and confocal sections as described below), we retrained the same 2D multiscale architecture with 40 images excluded during development. Those same 40 images had been used to train or validate Boundaries2d. Both models scored 0.27 for boundary average precision when we gave each of the nine image groups equal weight (Methods). This modest absolute score reflects strict pixelwise scoring of soft multi-pixel wall predictions against thin traced boundaries in the brightfield and imprint groups (whereas the confocal groups scored 0.54 to 0.59), and the near-identical values confirm that Boundaries2d did not overfit its training images.

We ran the 3D BoundariesLight model on the complete floral-meristem volume and the retrained 2D model on *Sambucus* and *Linaria* epidermal fields. The output arrays retained the spatial dimensions of their inputs. The 2D model also responded to burned-in scale bars and text in the full 2D fields. With either normalization, BoundariesLight produced a visible patch pattern in the low-signal background of the floral meristem. The pattern persisted when overlapping predictions were weighted more heavily near the patch centers (Figure S8).

The 2D Boundary model followed visible petal-cell interfaces in *Hydrangea macrophylla* and protruding surface contours in *Lavandula angustifolia* (Figure 2I–L). Across six fields processed with the same settings, responses ranged from diffuse signal to distinct surface contours (Figure S10). The model also traced surface relief in *Tagetes* petals. In five focused ion beam SEM (FIB-SEM) planes from *Nicotiana benthamiana,* the responses were blurred and retained a tile pattern (Figure S9). The SEM images lacked cell-boundary references, so we assessed the predictions qualitatively.

### MX-CNN detects light and dark cell walls

We trained the 2D Boundary model (Boundaries2d.pt) to recognize cell walls whether they appear brighter or darker than neighboring cell interiors. During training, we randomly inverted the intensities of annotated plant images. In an illustrative Col-0 leaf epidermis image from the 2D training collection, the model traced bright and dark wall segments within the same field (Figure 3).

**Figure 3.**
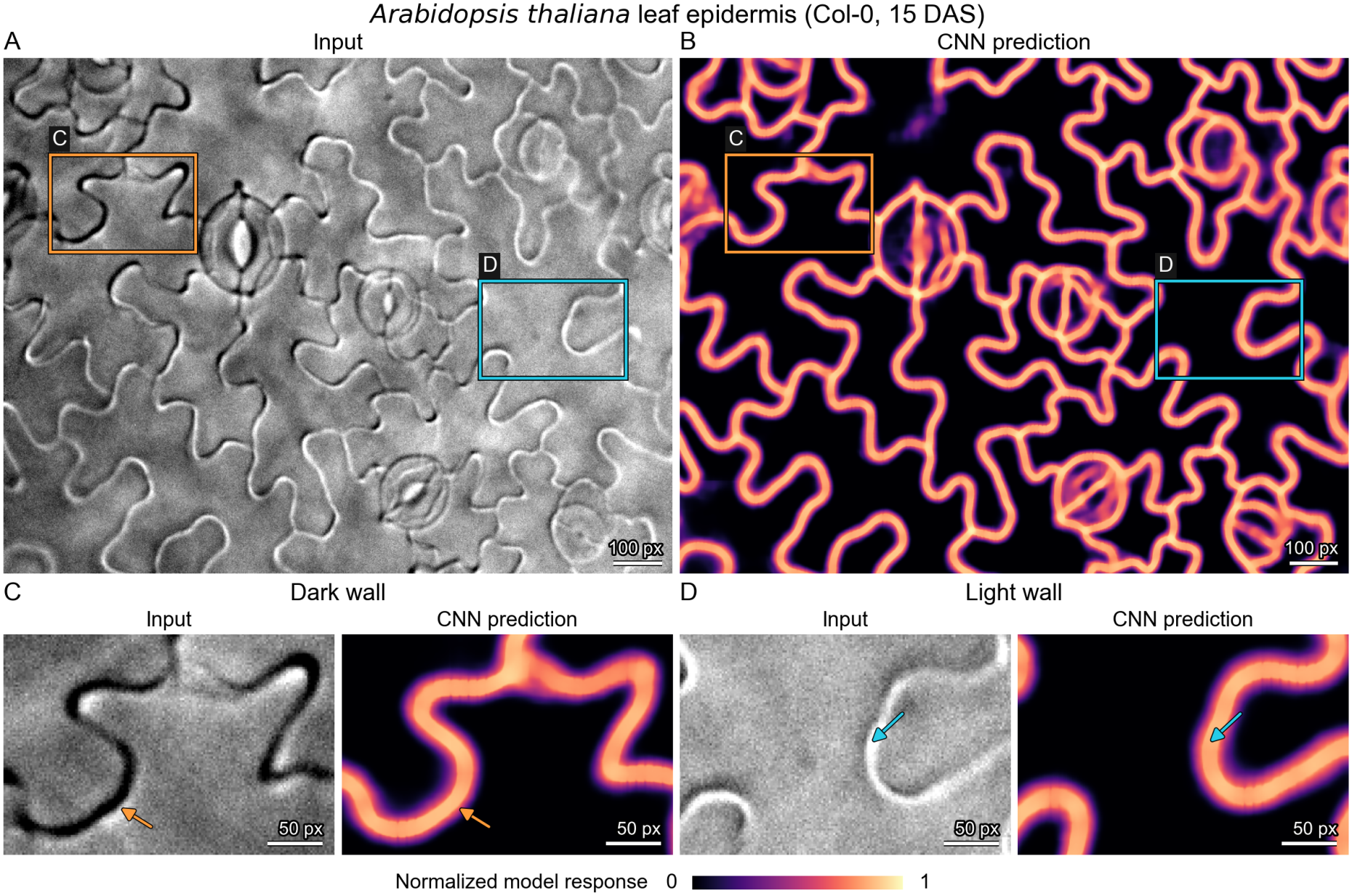
The boundary model traces bright and dark cell walls in Col-0 leaf epidermis. **(A)** Col-0 leaf epidermis (sample identifier Col-0 15 DAS 8) from the two-dimensional (2D) training collection. **(B)** Wall response from the 2D Boundary model (Boundaries2d.pt). **(C, D)** Enlarged views of the boxed regions, labeled C (orange) and D (cyan) in A and B. The left image shows the input and the right image shows the corresponding model response. Arrows mark a dark wall segment in C and a light wall segment in D. Colors show the wall response over its full stored range. Scale bars, 100 pixels in A and B and 50 pixels in C and D.

### Whole-ovule masks

The lightweight 3D Sample Mask model (MaskLight) produced foreground masks for six public *Arabidopsis thaliana* ovule volumes. We standardized each volume, ran tiled inference at half resolution and thresholded the predicted foreground probability at 0.5. Thresholding the saved half-resolution N_590 response at 0.30 of its stored range yielded a closed 3D sample surface mesh by marching cubes (Table S2).

### Slice-wise and 3D prediction in lateral roots

We compared the public 2D PlantSeg model, run slice by slice, with the corresponding 3D model on four light-sheet lateral-root volumes. The models differed in architecture and training as well as in their use of 3D context. Median boundary AP across complete volumes rounded to 0.50 for both models. Boundary AP was higher for the 2D model on 747 of the 1,408 planes with reference boundaries across the four volumes (53.1%) and for the 3D model on 661 planes (46.9%). The 3D model had a higher maximum F1 for each of the four complete volumes. Slice-wise inference provides an option when a suitable 3D model is unavailable (Figure S4 and Table S2).

### Tools to convert semantic segmentation to instance segmentation

We compared two MX-CNN segmentation pipelines with their reference implementations (Table 1). For the GoNuclear envelope pipeline, both implementations received the same boundary probability map. Although the initial watershed step produced different numbers of intermediate seeds (66 in MX-CNN versus 138 in PlantSeg), subsequent GASP agglomeration converged to 26 foreground segments in both outputs, agreeing in 99.98% of foreground voxels (140,845 of 140,867). For NucVerse3D center-vector tracking on a confocal shoot-meristem test stack, MX-CNN detected 588 nuclei in the raw stack and 1,318 after the published preprocessing. The reference implementation detected 1,308 nuclei with preprocessing. We compared total nuclear counts without matching individual nuclei between implementations.

For the ITK watershed postprocessing, we assessed the effect of Gaussian blurring using a single 3D Boundary prediction of a 512 × 512 × 209-voxel confocal shoot meristem (Kierzkowski et al., 2012). We tested Gaussian sigma values of 0, 1.5, 2 and 3 voxels at each of two fixed watershed levels, 0.02 and 0.05. After excluding the largest segment as background, we defined small fragments as segments smaller than 15% of the median remaining segment size in each run. Increasing sigma from 0 to 2 voxels reduced small-fragment counts from 2,896 to 95 at level 0.02 (96.7%) and from 849 to 72 at level 0.05 (91.5%). Total segment counts ranged from 4,591 to 8,967 across the tested settings. Native MGX watershed segmentation of the same stored inputs reproduced all eight label partitions (Table S9).

### Automated 3D ovule segmentation and cell volume evaluation

To connect boundary prediction with cell-level measurements, we processed seven public *A. thaliana* ovule test volumes from BioImage Archive accession S-BIAD1392. In MorphoGraphX, we converted the 3D Ovule Wall predictions to cell labels with ITK watershed and measured cell volumes with Compute Volumes. We used sample N_511 to illustratethe workflow and choose fixed segmentation settings (Figure 1). We evaluated the other six volumes against the released cell references (Figure 4).

**Figure 4.**
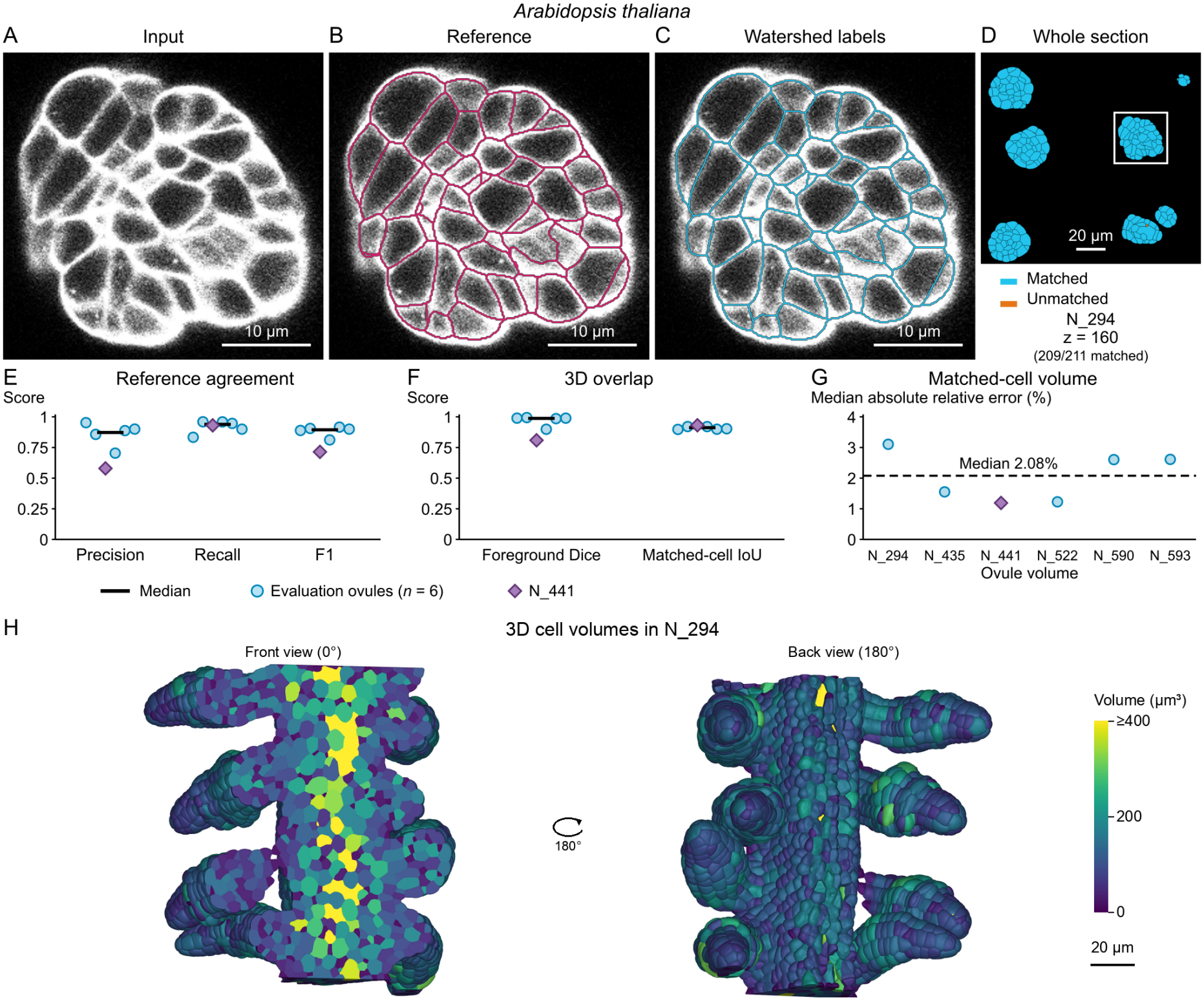
MX-CNN segmentation and cell volumes compared with public ovule references. **(A–C)** Matched region in the central optical section (zero-based z = 160) of *Arabidopsis thaliana* volume N_294, BioImage Archive S-BIAD1392. **(A)** Raw confocal image. **(B)** Public reference labels (magenta contours). **(C)** Automated Insight Toolkit (ITK) watershed segmentation (cyan contours). Panels A–C use the same display contrast, set from the intensities across the full section. **(D)** Complete section colored by three-dimensional (3D) label matching. Cyan marks labels that matched a reference cell. Orange marks unmatched labels. The rectangle shows the region in A–C. Scale bars, 10 µm in A–C and 20 µm in D. N_294 is shown as a representative volume at the median object F1. **(E)** Object precision, recall, and F1 using Hungarian one-to-one matching that maximizes 3D intersection over union (IoU), with IoU ≥ 0.5 defining a qualifying match. **(F)** Foreground Dice and per-volume median matched-cell IoU. **(G)** Per-volume median absolute relative volume error among qualifying matches. Cell volumes exported by Compute Volumes were compared with volumes calculated from the reference labels at the nominal voxel spacing of 0.150 × 0.150 × 0.235 µm (x, y, z). Each dot represents one complete volume. Black lines show the six-volume medians, with a dashed line at 2.08% in G. In E–G, purple diamonds identify N_441. We excluded N_511, the workflow example (Figure 1). We used the same segmentation settings for all six evaluation volumes (Methods). Visible tissue outside the reference labels in N_441 and N_522 contributes unmatched labels. F1 is the harmonic mean of precision and recall. **(H)** Opposing views of the 3D surface mesh of ovule N_294. Of the 3,008 segmented cells, 2,040 touched the background or the edge of the image. The mesh includes their exposed surfaces. Color shows the volume of each segmented cell within the image stack. Some surfaces are hidden in each view. Flat faces at the acquisition bounds show where labels meet the edge of the image. Color is capped at 400 µm³ for display. Scale bar, 20 µm.

We applied watershed segmentation to the N_511 prediction using a Gaussian sigma of 2 voxels, merging level 0.05 and six-neighbor connectivity. After removing the largest segment as background, we measured the volumes of 1,283 automatically segmented cells. Compute Volumes used the nominal voxel spacing to convert labeled voxels to physical volumes. The volume map places each measurement at the corresponding cell in the optical section (Figure 1B).

We scored the automated labels in all six evaluation ovules before manual editing. Median object precision, recall, and F1 were 0.872, 0.939 and 0.894, respectively. Object F1 ranged from 0.71 to 0.92. Median foreground Dice was 0.99. For cells matched to a reference, the median absolute volume error was 2.08% of the reference cell volume, and the median 3D overlap (intersection over union) was 0.91. We calculated both medians first within each ovule and then across the six ovules (Figure 4E–G and Table S4). N_294 is shown as a representative volume at the six-volume median object F1 (Figure 4A–D). Inspection showed visible tissue outside the public reference annotations in N_441 and N_522. The whole-volume scores therefore reflect both segmentation differences and gaps in reference coverage (Figure S2 and Table S4). Scoring the ovule body and its attachment while excluding reference cells at the image edges raised object F1 from 0.71 to 0.89 in N_441 and from 0.81 to 0.92 in N_522 (Figure 4 and Table S10). In the raw optical sections, some interfaces in the reference and predicted labels lacked a continuous visible wall (Methods and Table S10).

The resulting 3D cell labels can be converted directly into tissue surface meshes colored by cellular measurements such as cell volume for visual inspection and quantitative analysis, illustrated by the 2,040 exposed surface cells of ovule N_294 (Figure 4H).

## Discussion

Quantifying how tissues develop requires a chain of steps: predicting where cell boundaries lie (semantic segmentation), identifying individual cells from those predictions (instance segmentation), and measuring them (quantification). Errors made at each step carry through to the next, and they often only become apparent when measurements are examined against the original images. A classic example is lineage tracking, where segmentation errors become obvious. When the steps are spread across different programs, tracing an unexpected measurement back to its cause means moving between software, file formats and coordinate systems, and fixing it often means repeating the whole chain. MX-CNN brings all three steps into one environment. Predictions, labels and measurements share the same image coordinates, so an unusual cell volume can be traced back to its label and to the prediction it came from, and the label can be corrected in place before analysis (Figures 1 and S11).

MorphoGraphX already connects imaging to quantification on curved tissue surfaces in 2.5D (Barbier de Reuille et al., 2015; Strauss et al., 2022). For full 3D volumes, existing tools each cover part of this chain. Model repositories and deep-learning platforms such as the BioImage Model Zoo, deepImageJ, ZeroCostDL4Mic, DL4MicEverywhere, and BiaPy lower the barrier to training, sharing, and running models (Ouyang et al., 2022; Gómez-de-Mariscal et al., 2021; von Chamier et al., 2021; Hidalgo-Cenalmor et al., 2024; Franco-Barranco et al., 2025), and viewer plugins in napari such as µSAM support interactive segmentation (Chiu et al., 2022; Archit et al., 2025), yet they generally rely on separate Python environments or leave 3D label curation, tissue-mesh extraction, and quantitative morphogenesis analysis to downstream tools. PlantSeg and ilastik go from prediction to segmentation (Wolny et al., 2020; Berg et al., 2019), whereas MorphoLibJ and 3D workflows in MorphoGraphX have traditionally started from an existing segmentation, or segmented stacks that have been preprocessed by CNN tools externally (Legland et al., 2016; Barbier de Reuille et al., 2015; Strauss et al., 2022). MX-CNN is not intended to replace these tools. Rather, it allows models developed with them to feed directly into the quantification already available in MorphoGraphX, including cell geometry, tissue meshes, lineage tracking and growth analysis. An important part of this is postprocessing. Models increasingly differ in what they predict, and boundary probabilities, seeds, flow fields and center vectors each need their own route to cell labels. A model is only reusable if that route is available with it. By implementing these routes natively and checking selected outputs against the reference implementations, MX-CNN makes models from several families usable without installing the Python environments in which they were developed.

Our compatibility tests show that trained models themselves are portable: run on the same inputs, five models from the BioImage Model Zoo gave essentially the same predictions in MX-CNN as in their original software, and TorchScript and ONNX exports of the same model agreed closely. What travels less well is the information needed to use a model correctly. CNNs are sensitive to the voxel size (including voxel anisotropy), intensity scaling and array axis conventions of their training images, distinct from the flips and rotations commonly used for data augmentation, and getting any of these wrong degrades predictions without producing an error. Some of the models we tested needed preprocessing to restore their documented input scaling and axis orientation. Because bare TorchScript and ONNX files have no agreed way to describe these requirements, they are usually recorded, if at all, in separate documentation or sidecar files such as BioImage Model Zoo resource descriptions (Ouyang et al., 2022). The MX-CNN metadata stores model provenance, license, input and output specifications and training voxel sizes inside the model file, so that this information stays with the weights. MX-CNN imports and exports BioImage Model Zoo packages directly through Stack/CNN/Model Metadata, with a companion conversion script (bioimageioConvert.py) for older packages and PyTorch state-dict or TensorFlow/Keras models. Automatically executing arbitrary external preprocessing chains at inference remains a useful next step.

No single model performed best in every comparison. The 3D Boundary model gave the highest boundary scores in the floral-meristem series, while BoundariesLight gave up a small amount of accuracy for about half the inference time and memory for 128 × 128 × 128-voxel patches, which matters when GPUs are small or unavailable. In lateral roots, a 2D model applied slice by slice performed similarly to the corresponding 3D model by average precision, although the 3D model had a higher maximum F1 in each volume. Because performance depends on the sample and how it was imaged, published benchmarks are only a partial guide, and the most reliable way to choose a model is to try candidates on one’s own images. Running models in a common environment, through the same downstream pipeline, makes such comparisons straightforward: users can swap models on the same tissue and judge the outcome by the measurements they care about. Slice-wise inference further widens the choice. 2D models are far more widely available than 3D models, and 2D training data are much quicker to annotate, so a 3D stack can still be processed when no suitable 3D model exists.

Where existing models fall short, MX-CNN supports training new ones. Labels curated in MorphoGraphX can be exported as training data, and models trained with mxcnn return with their training history embedded. Producing complete annotations is usually the largest cost of training. Loss exclusion allows partially annotated images to be used, so that carefully curated regions can contribute without labeling an entire volume. In our single comparison, loss exclusion shifted predictions toward higher precision and lower recall rather than improving overall scores, and, as noted in Results, can leave a less clean background, so its benefit is likely to depend on how densely images are annotated. To illustrate what training for a new imaging method can add, we trained a 2D Boundary model using a curated 2D training collection (annotated cleared leaves, epidermal imprints and confocal sections). It detects both bright and dark walls in Col-0 brightfield, differential interference contrast (DIC), and petal SEM images (Figures 2, 3, S9, and S10), where contrast varies across the field and walls can appear lighter or darker than surrounding cells. This extends brightfield epidermal segmentation beyond specialist leaf tools such as LeafNet (Li et al., 2022) to cleared tissue, surface imprints, and SEM images with mixed wall contrast. These label-free imaging methods require no fluorescent markers and are widely used across tissues and species that are difficult to transform. Models for them extend cell-level quantification beyond the fluorescent reporter lines on which most existing models were trained.

Our ovule analysis also illustrates the limits of segmentation scores as a measure of usefulness. Some disagreements with the published references came from tissue the references did not cover and from reference boundaries that crossed regions with no visible wall, so whole-volume scores mixed segmentation errors with reference errors. For most biological questions, what matters is whether measurements are accurate enough for the comparison being made. For matched cells, uncorrected first-pass labels gave a median absolute volume error of about 2% (Figure 4G), and the remaining errors were concentrated in identifiable cells that can be inspected and corrected. This supports treating automated segmentation as a first pass to be reviewed against the images, rather than as a final result, a workflow that MX-CNN is designed to support. By connecting model reuse, segmentation, correction and quantification, MX-CNN lets researchers benefit from the growing number of published models without leaving the environment in which they analyze cell and tissue shape.

### Limitations of the study

Our evaluations were limited in scope. Segmentation comparisons used uncorrected labels from a small number of public datasets, mostly from *Arabidopsis thaliana.* The four floral-meristem volumes were time points from one meristem, and the loss-exclusion comparison used a single training run per condition. The SEM examples had no reference annotations and were assessed only qualitatively. Our 2D Boundary model also responded to burned-in scale bars and text, and full-field BoundariesLight predictions showed patch-associated patterns in low-signal background regions that persisted even when overlapping predictions were weighted more heavily near patch centers (Figure S8), so predictions should be inspected before segmentation. Finally, MX-CNN makes it easy to run a model, but cannot ensure that the model suits a given image. Users still need to match voxel size and image contrast to the training data and validate results on their own samples.

## Resource availability

### Lead contact

Further information and requests for resources should be directed to the corresponding authors, Mateusz Majda and Richard S. Smith.

### Materials availability

This study did not generate new biological materials or physical reagents.

### Data and code availability

The companion Zenodo source-data archive (MX-CNN source data.zip) contains the per-volume exclusion-mask scores (Data S1.csv), ovule results (Figures 4 and S2, Tables S4 and S10), floral-meristem results (Tables S5 and S7), the four time points in the loss-exclusion comparison (Figure S6), the 40-image comparison by source group, and the eight watershed conditions and native verification results (Table S9). The companion mxcnn training and model-export source is licensed under GNU General Public License version 2 or later (GPL-2.0-or-later). The source data, figures, evaluated checkpoints and adapters with SHA-256 checksums, companion mxcnn training and conversion source (mxcnn.tar.gz), BioImage.IO example exports, and installable Ubuntu 24.04 packages for MorphoGraphX, MorphoDynamX, and the MX-CNN, PlantSeg and NucVerse3D model collections are deposited at Zenodo (https://doi.org/10.5281/zenodo.24972515).

MX-CNN is distributed as the CNN add-on of MGX (https://morphographx.org/software/) and archived as installable packages in the companion Zenodo deposit (https://doi.org/10.5281/zenodo.24972515), with models organized by output layout. Users can load TorchScript or ONNX files through the model chooser or model directories. PlantSeg and NucVerse3D models are optional packages. The MX-CNN model package ships core models in both TorchScript (.pt) and ONNX (.onnx) formats where applicable, including Boundaries2d.pt, the model used for the Col-0 leaf prediction (Figure 3), along with Boundaries, BoundariesFine, BoundariesLight, Mask, MaskLight, Nuclei, GoNuclear, GradientField and GradientFlow models (Table S1).

The seven raw *A. thaliana* ovule volumes and corresponding segmented cell references used for the 3D analysis are publicly available from the BioImage Archive under accession S-BIAD1392 (Tofanelli et al., 2024). The public *A. thaliana* ovule checkpoint used to generate the 3D wall predictions is deposited at Zenodo (Wolny and Cerrone, 2023b).

The publicly distributed models and test records used in the compatibility analysis are available through their original BioImage.IO and Zenodo records. The model set comprises the 2D fluorescence-nuclei model (Pape, 2022), the 3D live mouse-embryo model (Wolny and Bondarenko, 2022), the CebraNET volume-SEM model (Hennies, 2023), the 2D *A. thaliana* apical-stem model (Wolny and Cerrone, 2023a), and the 3D fixed mouse-embryo model (Bondarenko and Wolny, 2022).

The four lateral-root volumes and segmented references used for the slice-wise comparison are available from the public PlantSeg test collection at https://osf.io/tn4xj/. The 2D lateral-root model is deposited at Zenodo with a Creative Commons Attribution 4.0 (CC BY 4.0) license (Wolny, 2023), and the 3D model with an MIT license (Wolny and Cerrone, 2022).

The four floral-meristem volumes and segmented cell references used for the external 3D wall comparison are available from Figshare (Kar, 2021). The source floral-development collection was deposited by Refahi et al. (2021).

The *Nicotiana benthamiana* FIB-SEM volume and five manual region-of-interest annotations used for the qualitative 2D electron-microscopy example are available from the Electron Microscopy Public Image Archive (EMPIAR) under accession EMPIAR-12659 (Creative Commons CC0 public-domain dedication).

The plant surface field-emission SEM images (Figures 2I–L, S9, and S10) are from the public NanoSuit imaging collection of Takehara et al. (2019) (Figshare collection 4446026; CC BY 4.0). The original *Hydrangea macrophylla* and *Tagetes erecta* fields are i_petal_3.tif and l_petal_3.tif (records 7477877 and 7477907). Additional source records are 7477766 *(Asplenium trichomanes),* 7477778 *(Dendrobium* hybrid), 7477847 *(Prunus spachiana),* 7477874 *(Phlox subulata),* 7477886 *(Lavandula angustifolia)* and 7477901 *(Rosa* × *hybrida)*.

The assembled 2D training collection combines images and annotations from multiple sources. Cell-contour coordinates from the epidermal imprint collection are publicly available in Contours.tar.gz within the Zenodo dataset of Trozzi et al. (2025) under CC BY 4.0 (https://doi.org/10.5281/zenodo.15184043). The cleared-leaf DIC images and remaining assembled 2D HDF5 training pairs are available from the corresponding authors upon reasonable request, subject to the reuse terms of the original datasets.

For the 49-volume 3D whole-sample mask collection, the Zenodo source data include the full stack inventory (dimensions and voxel spacings) and paired optical and mask sections for the six illustrated specimens (Figure S3 and Table S3). The complete 3D HDF5 image-mask volumes are available from the corresponding authors upon reasonable request, subject to the redistribution terms of the contributing datasets.

## Acknowledgments

M.M. was supported by the University of Lausanne and by Starting Grant PS00-3_234905 from the Swiss National Science Foundation. R.S.S. was supported by an Institute Strategic Programme grant (BB/X01102X/1) from the Biotechnology and Biological Sciences Research Council to the John Innes Centre.

## Author contributions

Conceptualization: N.T., M.M., R.S.S.; Methodology: N.T., M.M., R.S.S.; Software: N.T., B.L., R.S.S.; Validation: N.T., M.M., R.S.S.; Formal analysis: N.T.; Investigation: N.T., R.S.S.; Resources: N.T., G.T.S.B., M.M., R.S.S.; Data curation: N.T., G.T.S.B., R.S.S.; Writing - original draft: N.T., M.M., R.S.S.; Writing - review & editing: N.T., G.T.S.B., B.L., M.M., R.S.S.; Visualization: N.T.; Supervision: M.M., R.S.S.; Project administration: N.T., M.M., R.S.S.; Funding acquisition: M.M., R.S.S.

## Supplemental information

Figures S1–S11 and Tables S1–S10 are included below.

Data S1 (Data S1.csv, deposited in the companion Zenodo source-data archive). Per-volume exclusion-mask comparison scores for the four floral-meristem time points.

## Methods

### Key resources table

| **RESOURCE** | **SOURCE** | **IDENTIFIER** |
|---|---|---|
| **Deposited data** |  |  |
| Public ovule raw images and cell labels | Tofanelli et al. (2024) | BioImage Archive S-BIAD1392 |
| Epidermal cell-contour dataset | Trozzi et al. (2025) | Zenodo record 15184043 |
| Lateral-root test images and labels | Schütz et al. (2021); PlantSeg public test collection | https://osf.io/tn4xj/ |
| Floral-meristem images and labels | Kar (2021); Refahi et al. (2021) | Figshare: https://doi.org/10.6084/m9.figshare.14447079.v1 |
| *Nicotiana benthamiana* focused ion beam scanning electron microscopy (FIB-SEM) volume | Hurník Konečná et al. (2026) | EMPIAR-12659 |
| Plant surface field-emission scanning electron microscopy (FE-SEM) images | Takehara et al. (2019) | Figshare collection 4446026; source records listed in Data and code availability |
| Whole-sample image-mask collection | This study; 49 Hierarchical Data Format version 5 (HDF5) pairs | Table S3 |
| **Software and algorithms** |  |  |
| MorphoGraphX (MGX) and MorphoDynamX | Barbier de Reuille et al. (2015); Strauss et al. (2022); this study | https://morphographx.org/software/; Zenodo: https://doi.org/10.5281/zenodo.24972515 |
| mxcnn training and model-export source | Companion source; GNU General Public License version 2 or later (GPL-2.0-or-later) | mxcnn.tar.gz; Zenodo: https://doi.org/10.5281/zenodo.24972515; Data and code availability |
| PyTorch | Paszke et al. (2019) | https://pytorch.org/ (versions 2.6.0 and 2.11.0) |
| pytorch-3dunet | Wolny (2026) | https://github.com/wolny/pytorch-3dunet |
| scikit-image | van der Walt et al. (2014) | https://scikit-image.org/ |
| Open Neural Network Exchange (ONNX) Runtime | ONNX Runtime project | https://onnxruntime.ai/ |
| Numerical source data and checksums | This study | Zenodo: https://doi.org/10.5281/zenodo.24972515 (including Data S1.csv) |
| **Trained models** |  |  |
| Three-dimensional (3D) Ovule Wall model | Wolny and Cerrone (2023b) | VijayanUNet.pt; VijayanUNet.onnx |
| 2D Boundary model | This study | Boundaries2d.pt and Boundaries2d.onnx; Table S1; Methods |
| 3D Boundary and lightweight models | This study | Boundaries.pt, Boundaries.onnx, BoundariesFine.pt, BoundariesFine.onnx, BoundariesLight.pt and BoundariesLight.onnx; Table S1 |
| 3D Sample Mask models | This study | Mask.pt, Mask.onnx, MaskLight.pt and MaskLight.onnx; Table S1 |
| Additional 3D nuclei and flow models | This study | Nuclei.pt, Nuclei.onnx, GoNuclear/GoNuclear.pt, GradientField/GradientField.pt, GradientFlow/GradientFlowCells.pt, GradientFlow/GradientFlowNuclei.pt; Table S1 |
| Five public compatibility models | Original model depositors | Five persistent records listed in Data and code availability; Table S1 |
| 2D and 3D lateral-root models | Wolny (2023); Wolny and Cerrone (2022) | Zenodo records 7774537 (2D) and 7765026 (3D) |

### Experimental model and study participant details

We analyzed microscopy images from existing plant datasets and public model records. Training data for the two-dimensional (2D) Boundary model included DIC images of cleared leaf blades. The plant datasets also included the Col-0 leaf epidermis example (Figure 3), public *Arabidopsis thaliana* ovules, lateral-root primordia and floral meristems, and a 49-volume collection spanning ten plant-organ categories. Public mouse-embryo and fluorescence-nuclei model records were used for execution compatibility tests. No new experiments involving human participants or animals were performed for this computational evaluation. Dataset-specific acquisition information, original references and sample counts are reported below and in Tables S1 and S3–S5.

### Method details

#### MX-CNN inference workflow and computational environment

MorphoGraphX (MGX) provided the host environment for microscopy-stack handling and downstream label-based analysis. MX-CNN takes microscopy images as input, runs convolutional neural network (CNN) inference, and stores the predictions. The stored predictions can be converted into cell labels for inspection and measurement. We ran inference and capability tests across MorphoGraphX and MorphoDynamX, which share the identical C++ MX-CNN add-on and inference engine. Compatible TorchScript (.pt) models were loaded through LibTorch using the **Stack/CNN/CNN Prediction** command. We ran Open Neural Network Exchange (ONNX) models in MGX with ONNX Runtime. For the central processing unit tests, we applied a 2D ONNX model to a stack of three 256 × 256-pixel planes and a three-dimensional (3D) ONNX model to a 64 × 64 × 64-voxel stack. Both output stacks retained the input spatial dimensions. The model-zoo, lateral-root and floral-meristem comparisons used the host applications and settings specified below.

The interface supports 2D images, 3D volumes, 2D models applied slice by slice to volumetric stacks, and models with multiple output channels. MGX selects 2D or 3D inference from stack depth by default. Users can also specify dimensionality directly. Inputs larger than the model field of view are divided into overlapping patches using model-specific patch and stride settings. A configurable contextual border can be included around each patch so that only its central prediction contributes to blending. Predictions are combined across overlapping regions, and the selected output channel is stored in the MGX stack for subsequent processing.

Graphics processing unit (GPU) tests used an NVIDIA GeForce RTX 4090 on Ubuntu 24.04. The matched-format tests used PyTorch 2.11.0 (Paszke et al., 2019). We used MorphoGraphX for ovule CNN inference, Insight Toolkit (ITK) watershed segmentation and cell-volume measurements with Compute Volumes. We matched predictions to the public references and calculated statistical summaries in Python outside MorphoGraphX.

Direct capability tests evaluated 2D inference, 3D inference, slice-wise application of a 2D model and independent recovery of three output channels from a multi-output network (Table S2).

#### Full-field workflow tests for the retrained 2D holdout model and BoundariesLight

We ran the MX-CNN workflow tests in MorphoDynamX on an RTX 4090. The LibTorch inference engine used PyTorch 2.11.0 with CUDA 12.8. Full inputs were floral meristem FM6 volume 01 (161 × 428 × 428 voxels in z-y-x order), *Sambucus* (1,689 × 2,526 pixels) and *Linaria* (1,608 × 2,197 pixels). Original image sampling was retained. FM6 source coordinates and published sampling are specified below. The scale bars use the published physical sampling (Figure S8). The 3D patch, stride and padding were 128^3^, 64^3^ and 8^3^. The 2D settings were 512^2^, 256^2^ and 32^2^. Input standardization was disabled for the model-specific adapters.

Inputs were supplied as unsigned 16-bit values divided by 65,535. The 2D adapter restored raw intensity units and calculated Z-scores using the population standard deviation with a floor of 0.1 before the unchanged retrained 2D holdout network. The 3D adapter restored raw intensity units before BoundariesLight applied its original normalization, which uses the sample standard deviation with a floor of 0.1. The original BoundariesLight export was also tested without the unit conversion. Network weights were unchanged. The outputs were rescaled independently to unsigned 16-bit values and saved as normalized responses. We retained the burned-in text and scale bars in both full-field 2D images.

We compared predictions from complete volumes and co-located crops to assess sensitivity to image context. We measured the average background response in a fixed low-intensity region (z = 70–90, y = 360–419 and x = 80–339, zero-based coordinates). To check the effect of patch blending, we reconstructed the volume from individual patch predictions, giving more weight to values near each patch center (Figure S8).

#### Compatibility tests with externally distributed models

We tested how closely MX-CNN reproduced the outputs of models developed and distributed outside MGX. Five BioImage.IO models were evaluated using their released test inputs and reference outputs from their original software workflows. The set comprised a 2D fluorescence-nuclei model, a 2D *A. thaliana* apical-stem boundary model, a 3D live mouse-embryo boundary model, a 3D fixed mouse-embryo nuclei and boundary model, and the CebraNET 3D membrane model for volume scanning electron microscopy (SEM). Each checkpoint was used without retraining.

The released inputs were represented in the native application using their documented dimensionality and intensity range. The test data consisted of 256 × 256- and 512 × 512-pixel 2D images, two 32 × 128 × 128-voxel mouse-embryo volumes, and one 64 × 64 × 64-voxel volume-SEM cube. A TorchScript input/output adapter for each model reversed the y axis at the interface between the host and model and restored the output to the image orientation in the host. The two mouse-model adapters also restored the expected input intensity scaling. The adapters preserved the trained weights. For CebraNET, the TorchScript filename suffix was adapted for the model chooser. For models with multiple outputs, the individual channels were selected and saved separately through MX-CNN.

Outputs from MorphoDynamX were compared with the corresponding released predictions after independent min-max scaling, because the storage conventions differed between the two sets of outputs. Numerical agreement was assessed using Pearson correlation. The 2D outputs correlated with their released counterparts at *r* ≈ 1.00. The 3D outputs correlated at *r* = 0.99 for the live-mouse boundary channel, *r* ≈ 1.00 and 0.99 for the fixed-mouse nuclei and boundary channels, respectively, and *r* = 0.98 for the CebraNET membrane channel. These tests assessed model loading, inference dimensionality, output-channel selection and agreement in spatial output patterns after scaling. The separate application analyses assessed agreement with reference annotations and measurements of matched cells.

Format equivalence was examined separately using matched TorchScript and ONNX exports of the 2D Boundary and 3D Confocal Boundary models. We ran both exports on fixed synthetic inputs in controlled PyTorch and ONNX Runtime tests. We also tested the TorchScript and ONNX exports in MGX. The ONNX output stacks retained the input dimensions. Model identities, input conventions and numerical comparisons are summarized in Table S2.

For the optical panels (Figure 2), the model sources were Wolny and Cerrone (2023a) for A–B, Wolny (2023) for C–D, Wolny and Bondarenko (2022) for E–F, and Bondarenko and Wolny (2022) for G–H (see also Bondarenko et al., 2023). Lateral-root images were obtained from the PlantSeg test collection (Wolny et al., 2020).

We ran MX-CNN on the optical examples (Figure 2) with unchanged public weights and the documented coordinate and intensity adapters. The lateral-root example, Movie1_t00045_crop, used source z112, y180:450 and x270:670. We fixed the crop before inference and used normalization statistics calculated from the full volume. Live-mouse membrane sample tp73 was displayed at z83, y200:840 and x0:512. The fixed-mouse sample E19_Ab2 was displayed at z35, y370:764 and x0:394. The complete animal volumes were processed before their display crops were selected. Indices are zero-based with exclusive upper bounds. Every prediction pixel in each crop was retained without smoothing, sharpening, thresholding, response masking or manual correction. Each animal example is a single plane. Raw display contrast uses the 1st–99th percentiles of each displayed crop (0–70 in C, 100–754 in E and 136–45,890 in G), with source aspect ratios preserved. Optical response colors are min-max normalized over each complete output channel.

We used matched reference inputs to calculate the correlations reported in the legend (Figure 2). For the apical-stem score, we compared the MorphoDynamX prediction with the released output. For the lateral-root score, we compared the MX-CNN prediction for a separate 320 × 320-pixel crop at z = 50 with the prediction from an independent forward pass using the released weights. The mouse scores use separate released 32 × 128 × 128-voxel test inputs. Display calibration follows the source records. The x-y-z sampling was 0.1625 × 0.1625 × 0.250 µm for the lateral root and 0.231 × 0.231 × 1.00 µm for the fixed mouse E19_Ab2. The tp73 source lacks physical calibration, so its scale bars are in source pixels. Mouse images are from the public dataset of Bondarenko (2022), distributed under Creative Commons Attribution 4.0 (CC BY 4.0).

#### Slice-wise 2D inference in public 3D lateral-root volumes

Slice-wise inference was evaluated using four public *A. thaliana* light-sheet volumes of lateral-root primordia and their segmented cell references from the PlantSeg test collection: Movie1_t00006_crop, Movie1_t00045_crop, Movie2_T00010_crop and Movie2_T00020_crop (Wolny et al., 2020). The four volumes comprise two time points from each of two movies. The source movies show live 4- to 5-day-old seedlings carrying the sC111 reporter, including the UB10pro::PIP1,4-3xGFP membrane signal, imaged every 30 min on a Luxendo Bruker MuViSPIM (Schütz et al., 2021). The supplied arrays have voxel dimensions of 0.250 × 0.1625 × 0.1625 µm in z-y-x order. The public 2D Lateral Root Primordia model and corresponding 3D model were obtained from their Zenodo records (Wolny, 2023; Wolny and Cerrone, 2022). Both models predict cell boundaries and were used without retraining.

We ran both models with MX-CNN in MorphoDynamX. The unsigned 8-bit input volumes were converted losslessly to unsigned 16-bit values, and full-volume Z-score standardization reproduced the preprocessing used during model training. Native standardization was disabled because the required operation was included with each model adapter. The 2D model was run with **Dimension =** 2, 256 × 256-pixel patches and a 192 × 192-pixel stride, producing one prediction for each input plane. The 3D model was run with **Dimension =** 3, 80 × 160 × 160-voxel patches and a 40 × 80 × 80-voxel stride in z-y-x order. We ran both models with CUDA and saved their continuous outputs as unsigned 16-bit Tagged Image File Format (TIFF) stacks. The saved outputs were reversed once along the y axis before comparison with the public Hierarchical Data Format version 5 (HDF5) arrays to align their coordinate conventions.

The segmented references were converted plane by plane into in-plane cell boundaries using the scikit-image find_boundaries function with connectivity 2 and thick boundary mode (van der Walt et al., 2014). Evaluation was restricted to the labeled tissue and its reference boundaries. Boundary average precision (AP) was calculated from the continuous output values for each complete volume and for every plane containing a reference boundary. We also calculated maximum F1 across all stored output thresholds as a descriptive metric. The two public models differ in architecture, training scale and access to information across z. The comparison therefore evaluates the released 2D and 3D workflows as implemented.

#### Exclusion-mask training comparison on external floral-meristem volumes

Two otherwise identical 3D boundary networks were trained from automatically generated labels in the N_590 ovule volume. The labels came from the first pass of segmentation in MGX. We retained each label with probability 0.5, keeping 363 of 759 identifiers in the training block (zero-based sections 0–95) and the complete set in the separate calibration and evaluation blocks. The networks used the same architecture, initialization, optimizer, loss and 400-step training schedule. Only loss exclusion differed between the two runs.

The thresholds were 0.70 with exclusion disabled and 0.85 with exclusion enabled. Each was selected on the N_590 calibration block and then transferred unchanged to four public *A. thaliana* floral-meristem volumes with segmented cell references. We calculated boundary AP from the continuous outputs and reported the maximum boundary F1 across output thresholds as a descriptive measure. We also calculated precision, recall and F1 at the thresholds transferred from N_590. We chose the threshold giving the highest F1 among 18 equally spaced thresholds from 0.10 to 0.95 on a separate 24 × 64 × 64-voxel block (z, y, x) spanning sections 96–119. None of the floral-meristem volumes contributed to training or threshold selection.

#### Qualitative 2D inference in plant SEM images

Two public petal field-emission SEM images, *Hydrangea macrophylla* i_petal_3.tif and *Tagetes erecta* l_petal_3.tif, were obtained from the NanoSuit collection of Takehara et al. (2019). We removed the 64-row instrument footer from each 1,280 × 1,024-pixel source image. We retained the complete 1,280 × 960-pixel image region at its original sampling. The original 10 µm scale bars spanned 107 source pixels for *Hydrangea* and 33 for *Tagetes*, giving 0.093 and 0.303 µm per pixel, respectively. We used these two fields to illustrate the responses qualitatively.

Before inference, we selected one SEM field per taxon with the file suffix _3.tif. The fields were *Asplenium trichomanes* (c_leaf_3.tif), *Dendrobium* Snow baby × Snow angel cv. Angel (d_petal_3.tif), *Prunus spachiana* f. *spachiana* (g_petal_3.tif), *Phlox subulata* (h-petal_3.tif), *Lavandula angustifolia* (j_petal_3.tif) and *Rosa* × *hybrida* (k_petal_3.tif) (Takehara et al., 2019). We removed the 64-row instrument footer and retained each full 1,280 × 960-pixel field. The checkpoint, patch size, stride and standardization were held fixed, and no spatial resampling was applied. We processed the six fields and the *Hydrangea* control in MorphoDynamX and show all six input-response pairs (Figure S10). We selected *Lavandula* to illustrate its protruding surface after visual comparison with *Hydrangea* (Figure 2). Original 10 µm bars spanned 54 pixels in *Dendrobium* and 107 pixels in the other five fields, giving 0.185 and 0.093 µm per pixel, respectively.

Five low-resolution TIFF planes (s0002, s0508, s1198, s2702 and s2805, each 1,225 × 471 pixels) were obtained from the public *Nicotiana benthamiana* epidermal-cell focused ion beam SEM (FIB-SEM) volume in the Electron Microscopy Public Image Archive (EMPIAR), accession EMPIAR-12659 (Hurník Konečná et al., 2026). The complete archive contains 6,113 low-resolution planes and five manual binary annotations of the acquisition region of interest. These annotations are not cell-wall or cell-instance references.

We ran the 2D Boundary model (Boundaries2d.pt) without retraining on the surface SEM images and FIB-SEM planes. We set **Dimension =** 2, enabled standardization, and used 256 × 256-pixel patches with automatic 32-pixel contextual borders and a 128 × 128-pixel stride. CUDA was enabled and the input pixel grid was retained. MorphoDynamX produced one response plane per input (Figures S9 and S10). Surface SEM input displays use the 1st and 99th intensity percentiles, and responses use the saved unsigned 16-bit range. We mapped this same response range to the common color key (Figure 2I–L). The cyan overlays use continuous response-dependent opacity with a maximum of 0.70, without thresholding (Figure S9). FIB-SEM input and response displays use their respective 0.5th and 99.5th percentiles. No smoothing, sharpening, or manual correction was applied during figure preparation. The surface SEM images have no cell-boundary annotations, and the FIB-SEM annotations mark acquisition regions only. We assessed all SEM examples qualitatively.

#### External comparison in public floral-meristem volumes

The external 3D comparison used four public *A. thaliana* confocal volumes of a floral meristem and segmented cell references from Kar et al. (2022), available through Figshare. Cases 01–04 are images of one floral meristem, FM6, at 26, 44, 56 and 69 hours in the live-development series of Refahi et al. (2021). The source images were acquired on Zeiss LSM780 or LSM700 upright confocal microscopes with 20× or 40× water-dipping objectives using a plasma-membrane yellow fluorescent protein marker or FM4-64 membrane stain. The 3D Boundary model was trained on other volumes.

Cases 01–04 retain the complete in-plane extent of the corresponding published FM6 stacks and the zero-based Z intervals 39–200, 99–340, 69–250 and 181–382, respectively, with upper bounds excluded. The original Refahi TIFFs record approximately isotropic voxel spacings of 0.195 µm (0.194 to 0.195 µm across the four stacks). We analyzed the raw images and segmented references released by Kar et al. (2022) as crops at their original pixel coordinates and sampling. Scale bars for these comparisons use the published physical sampling (Figures S5 and S8).

The 3D Boundary and 3D Confocal Boundary models were run in MGX using 64 × 64 × 64-voxel input patches, an eight-voxel contextual border on every face and a 32 × 32 × 32-voxel stride. For each boundary-model patch, μ and σ denote the mean and standard deviation of its voxel intensities. We normalized intensity x as (x − μ) / max(σ, 0.1), and only the central 48 × 48 × 48-voxel prediction contributed to overlap blending. The public PlantSeg 3D Ovule Wall model was run with 32 × 64 × 64-voxel input patches, an eight-voxel contextual border and a 16 × 32 × 32-voxel stride. The PlantSeg patch and stride dimensions are in x-y-z order. For this model, the complete input volume was standardized by subtracting its mean and dividing by its mean absolute deviation. The published training configuration for the PlantSeg checkpoint specifies global Z-score normalization (Wolny and Cerrone, 2023b). All three models were run in three dimensions with CUDA enabled, and their continuous outputs were stored as unsigned 16-bit MGX stacks.

Reference wall bands were extracted from transitions between neighboring cell identifiers. The published references encode extra-tissue background as label 1, so evaluation was restricted to labeled tissue and its outer boundary. Boundary AP was calculated directly from each continuous prediction and used as the principal metric. Maximum boundary F1 across the stored output range was also reported descriptively. We summarized the scores by volume and calculated the median across the four time points from the same meristem.

#### BoundariesLight and 2D holdout model development and evaluation

BoundariesLight is a 16-feature 3D attention U-Net. Training used 128^3^-voxel patches, a batch size of two and 400 patches per epoch for 1,000 epochs. The epoch-902 checkpoint was selected by validation performance. Training and validation data included stacks from Kierzkowski et al. (2012) and Willis et al. (2016). The loss-exclusion configuration also includes ovule data from Vijayan et al. (2021).

The Willis2016 cohort contains 124 aligned image-label pairs from six plants (Willis et al., 2016). To prepare the 3D training stacks, the published unsigned 8-bit TIFFs were converted to 32-bit floating-point arrays and rescaled by a factor of 0.5 along each spatial axis using linear interpolation with anti-aliasing, while the corresponding label arrays were rescaled by nearest-neighbor interpolation with source background label 1 reassigned to 0 and all other cell identifiers retained. The original dataset tables report in-plane sampling of 0.220 or 0.240 µm and time-point-specific Z-stretch factors. The training HDF5 files retain nominal grid spacing without the source Z-stretch correction.

To check for overfitting, we trained a separate 48-feature, five-layer multiscale 2D holdout model (Boundaries2D.pt). Training used 512 × 512-pixel patches, a batch size of four and 100 patches per epoch for 1,000 epochs. The epoch-738 checkpoint was selected by validation performance. Deduplication yielded 279 images split into 197 training, 42 validation and 40 evaluation images. Images from the same specimen or acquisition series were kept in a single subset to prevent leakage across splits. The Boundaries2d training set included 37 of the 40 comparison images, and its validation set included the other three. In the Willis subset, four test slices at 44 hours and two training slices at 36 hours came from plant 2. Hard boundaries were derived from the label arrays, with exclusion masks controlling which voxels contributed to the loss. The 40-image evaluation used 512-pixel patches with a stride of 448 on each axis. We subtracted the mean of each patch, divided by its standard deviation with a floor of 0.1, and averaged predictions where patches overlapped. We used the input-normalization adapter in the full-field workflow tests.

The 28 Willis-derived 2D inputs were extracted from named Z planes of the published full-resolution stacks. To match the larger pixel cell dimensions of the brightfield and epidermal-imprint cohorts, background label 1 was reassigned to 0, each plane was cropped to its nonzero-label bounds, and both in-plane axes were enlarged with nearest-neighbor interpolation (24 images sevenfold, three sixfold and one eightfold), scaling their effective pixel spacing accordingly.

To construct boundary targets, the data loader eroded a mask for each label, including background label 0, using zero padding outside the crop. For uniform 128^3^ and 512^2^ background crops, this zero padding introduced a one-voxel boundary at the crop faces, which may contribute to the patch-associated background responses observed in low-signal regions (Figure S8).

We evaluated the unmodified BoundariesLight export in MGX with the padded protocol used for the evaluated 3D Boundary model (Boundaries). We aligned predictions from all three models to the reference orientation before scoring. We ran inference on the released test-image grids without physical resampling. We also report the highest F1 across the stored output thresholds. We tested the checkpoint selected on validation data (epoch 902) on the four floral-meristem volumes. For comparison, we also scored the final checkpoint (epoch 1,000) on the same volumes.

We measured inference in separate subprocesses on a workstation with an Intel Core i9-13900K and an RTX 4090. The runs used PyTorch 2.6.0 in inference mode, with 32-bit floating-point precision and a batch size of one. Identical FM6 volume 01 patches were used across models. After two warm-ups, we calculated median latency from seven runs on 64^3^-voxel patches and five runs on 128^3^-voxel patches. We synchronized CUDA for GPU timing and disabled CUDA Deep Neural Network library (cuDNN) benchmarking. Normalization was included. GPU memory was quantified as peak allocated memory for live tensors and workspaces. These measurements quantify inference on individual patches and exclude model loading, input/output, transfers and application overhead.

#### CNN model library and compatible exports

The model library includes networks for 2D wall prediction, 3D plant-cell boundaries, nuclei and multichannel tissue features (Table S1). For the Col-0 leaf prediction (Figure 3), we used the 2D Boundary model (Boundaries2d.pt and Boundaries2d.onnx). The legacy 3D Ovule Wall (VijayanUNet.pt and VijayanUNet.onnx), 3D Combined Plant Wall (BasselCombinedUNet.pt and BasselCombinedUNet.onnx) and 3D Nuclei (NucleiUNet.pt and NucleiUNet.onnx) models each produce one output channel. The 3D Meristem Multiclass model (WillisUNet.pt and WillisUNet.onnx) produces separate tissue-foreground, seed and boundary channels, whereas the 3D Ovule Nuclei/Envelope model (GoNuclear/VijayanNuclei.pt and GoNuclear/VijayanNuclei.onnx) produces nuclear-center and nuclear-envelope outputs and corresponds to the model reported by Vijayan et al. (2024). The MX-CNN model package additionally ships a 3D multiscale nuclei model (Nuclei.pt and Nuclei.onnx), a two-channel GoNuclear model (GoNuclear/GoNuclear.pt), a NucVerse3D-style nuclear center-vector model (GradientField/GradientField.pt), and Cellpose-style 3D flow models for cells and nuclei (GradientFlow/GradientFlowCells.pt and GradientFlow/GradientFlowNuclei.pt).

Two matched TorchScript and ONNX export pairs were used to test model-format equivalence. The 2D Boundary model (Boundaries2d.pt and Boundaries2d.onnx) is a multiscale U-Net with a single sigmoid boundary output. The 3D Confocal Boundary model (Confocal.pt and Confocal.onnx) is an attention U-Net with the same output structure. Their embedded metadata specify the architecture and training settings, including the number of base feature channels, augmentation settings and whether loss exclusion was enabled. The inference configuration supplies input standardization for these exports.

The 3D Boundary model evaluated in the floral-meristem and resource benchmarks (Boundaries.pt and Boundaries.onnx, archived in the companion Zenodo deposit) is a 15.4-million-parameter attention U-Net with one boundary-probability output. Its training data comprised naphthylphthalamic acid-treated *A. thaliana* shoot-apical-meristem stacks from Willis et al. (2016), ovule data from Vijayan et al. (2021) and tomato shoot-apical-meristem data from Kierzkowski et al. (2012). Training used random intensity inversion with a probability of 0.5. Loss exclusion was disabled. In the MX-CNN model package, 3D boundary prediction is provided by two 32-feature multiscale networks trained on the same three datasets (with loss exclusion on Vijayan et al., 2021) at two voxel spacings: Boundaries (Boundaries.pt and Boundaries.onnx, trained on images resampled to approximately 0.5 µm) and BoundariesFine (BoundariesFine.pt and BoundariesFine.onnx, trained at approximately 0.25 µm), alongside the lightweight 3.86-million-parameter attention U-Net BoundariesLight (BoundariesLight.pt and BoundariesLight.onnx, approximately 0.5 µm). Both 0.5 µm and 0.25 µm multiscale models are included because optimal boundary prediction depends on the voxel resolution and cell size of the imaged tissue.

The lightweight 3D Sample Mask model (MaskLight.pt and MaskLight.onnx) is a 4.42-million-parameter SampleMaskNet with a four-level residual encoder, an atrous spatial-pyramid-pooling bottleneck, an attention-gated decoder and one sigmoid foreground output. Training targets were generated from existing fully labeled confocal volumes by assigning all nonzero cell labels to the sample foreground and zero-valued voxels to the surrounding background. During mask training, we disabled loss exclusion and retained background-only regions as negative examples. MaskLight was trained for up to 1,000 epochs with batch size 1, learning rate 0.001, 16 feature channels, binary cross-entropy weight 0.5, positive-class weight 1 and surface weight 5. For each input patch, μ and σ denote the mean and standard deviation of its voxel intensities. We standardized intensity x as (x − μ) / max(σ, 0.1). We applied standardization before inference to supply the preprocessing required by the exported models. The MX-CNN model package also ships a full 32-feature multiscale 3D sample mask model as Mask (Mask.pt and Mask.onnx), trained at approximately 0.5 µm voxel spacing on the Kierzkowski et al. (2012) and Willis et al. (2016) datasets.

The companion 2D Boundary exports were used for format and interface testing. The TorchScript export was also used for the Col-0 example and qualitative SEM testing.

#### Adding models from other sources

MX-CNN accepts compatible networks saved as TorchScript (.pt) or ONNX (.onnx). Each network takes an image patch and returns one or more output channels on the same spatial grid. PyTorch networks can be exported with torch.jit.trace or torch.jit.script, or with torch.onnx.export using dynamic spatial axes so that the patch size can be chosen at inference. Networks from other frameworks can be converted to ONNX or ported into PyTorch. For NucVerse3D, we reproduced the Keras layers in PyTorch, loaded the released weights, and exported the models to ONNX. MGX writes each output channel to a separate store (CNN0, CNN1, …). Users can select a stored channel for postprocessing. When available, the recorded training voxel size provides a reference for input sampling. Users set input standardization (using per-patch standard deviation), patch size, stride and contextual border in the process parameters. Where a model expects an intensity scaling, axis orientation or output activation that cannot be set in this way, a short adapter applies the required transform without changing the trained weights, as in the five BioImage Model Zoo tests (Table S2). Descriptions, references, authors, licenses and training voxel sizes can be added to models in either supported format with the **Stack/CNN/Model Metadata** process or the equivalent mxcnn editMetadata.py script. Stack/CNN/Model Metadata also imports and exports BioImage Model Zoo packages directly, while the companion scripts/bioimageioConvert.py utility converts older packages and PyTorch state-dict or TensorFlow/Keras models to TorchScript or ONNX with MX-CNN axis ordering.

#### Built-in segmentation pipelines

Segmentation processes combine CNN inference and postprocessing in one step and can reuse a stored prediction without rerunning the network. **Stack/CNN/Segment Cells/ITK Watershed** smooths the wall-probability map with a Gaussian, applies an ITK morphological watershed to the smoothed map and removes the largest segment as background. **Stack/CNN/Segment Cells/GASP** implements the PlantSeg route of a distance-transform watershed followed by agglomeration with the generalized algorithm for signed graph partitioning (GASP) of superpixels over boundary-derived affinities (Wolny et al., 2020; Bailoni et al., 2022), using a 3D rather than slice-wise watershed. **Stack/CNN/Segment Nuclei/GoNuclear Boundary** applies the same route to the nuclear-envelope channel of GoNuclear networks, and **GoNuclear Center** segments the nuclear-center channel within its own thresholded foreground (Vijayan et al., 2024). **Stack/CNN/Segment Cells/Gradient Flow** and **Stack/CNN/Segment Nuclei/Gradient Flow** integrate Cellpose-style flow fields predicted by mxcnn gradient-flow networks (Stringer et al., 2021). **Stack/CNN/Segment Nuclei/Gradient Field** implements the NucVerse3D workflow (Vergara et al., 2026). Optional preprocessing applies shading correction, per-slice Wiener deconvolution and percentile stretching. After inference, the process tracks the predicted center vectors with momentum and detects seeds from the resulting tracer density. Default parameters follow the corresponding reference configurations, with departures documented for each process. For the GoNuclear comparison, we used the nuclear-envelope channel of the published test prediction for PlantSeg_3Dnuc_platinum (channel 1, Zenodo 8429203). We stored the probabilities as unsigned 16-bit integers and used the same map in MorphoDynamX and PlantSeg 1.6.2. Both used the published 3D watershed settings (threshold 0.4, seed smoothing of 2 voxels, minimum superpixel size of 50 voxels) and average-linkage GASP (β = 0.5, minimum segment size of 100 voxels). We treated the largest segment in each output as background, matched the remaining labels one to one to maximize total voxel overlap and calculated agreement over voxels labeled as foreground by either pipeline. For the NucVerse3D comparison, we counted the nuclei detected in the same meristem stack by MX-CNN with preprocessing enabled or disabled and by the reference implementation with preprocessing enabled.

#### Watershed sensitivity to Gaussian blurring

We used the complete 512 × 512 × 209-voxel tomato shoot-meristem T0 PI volume (Kierzkowski et al., 2012), with encoded voxel spacings of 0.4815, 0.4815 and 0.5035 µm along x, y and z. We used the same boundary-probability map from one Boundaries.pt inference run for all conditions. We ran MX-CNN prediction and Gaussian preprocessing in MorphoGraphX. TorchScript inference used PyTorch 2.6.0 on an NVIDIA GeForce RTX 4090.

Input voxel values were divided by 65,535. We ran inference on 160 × 160 × 160-voxel 3D patches in channel-first order, with an eight-voxel context border on each side. We used a stride of 72 voxels along each axis (stride factor 0.5), for 98 patches. We retained only the central 144 × 144 × 144-voxel output of each patch. Samples outside the image repeated the nearest border voxel. Each padded input patch was centered on its mean and divided by the larger of its mean absolute deviation and 0.1. Retained predictions were blended using normalized distance weights that decreased linearly with distance from the patch center. Inference was performed without spatial resampling, and the same boundary-probability map was used for all eight conditions. The probability map was smoothed separately at Gaussian sigma values of 0, 1.5, 2 and 3 voxels. The separable kernel used radius floor(3σ + 0.5) along each axis, normalized kernel weights and nearest-border extension. A sigma of 0 retained the unsmoothed map. After blurring, probabilities were clipped to [0, 1], multiplied by 65,535 and rounded to unsigned 16-bit values. Each resulting map was segmented at fixed probability-depth levels of 0.02 and 0.05, corresponding to integer filter levels of 1,311 and 3,277. No per-map intensity rescaling was applied.

The saved maps were imported into MorphoGraphX with Rescale set to No and segmented using Stack/ITK/Segmentation/ITK Watershed Auto Seeded (ITK 5.3.0). We set Fully connected and Mark Watershed Line to No to use six-neighbor connectivity without separating watershed lines. The largest segment was assigned label zero using Stack/Segmentation/Fill Label. Native MorphoGraphX watershed segmentation reproduced identical label partitions across all eight conditions (Table S9).

After removal of the largest segment, segment size was measured as the number of voxels carrying each nonzero label. We classified a segment as a small fragment if its size was below 15% of the median size of the remaining nonzero segments in that run. Fragment counts, total remaining segments, medians and cutoffs are reported for all eight conditions (Table S9).

#### Training-data ingestion and target generation

The companion mxcnn framework provides 2D and 3D architectures for boundary, per-cell distance and whole-sample foreground prediction. It reads aligned raw images together with either integer cell-instance labels or binary whole-sample masks from HDF5 files. The same spatial augmentation is applied to the image and annotation to keep them aligned. The training target is then generated from the augmented annotation.

For cell-instance annotations, the framework can derive boundary or per-cell distance targets after augmentation. For whole-sample annotations, the binary mask itself provides the supervised target, with 1 identifying the imaged sample and 0 identifying the surrounding background. The framework can also generate a loss-exclusion mask for training with cell-instance labels. This array weights the loss. A value of 1 excludes the voxel from the loss, and 0 keeps it in the loss. Labeled voxels and a three-voxel region surrounding them remain included, whereas more distant unlabeled background can be excluded. Excluding these voxels limits the influence of large unannotated regions on the loss.

Loss exclusion is not used for whole-sample foreground/background training. In that task, background is part of the biological classification problem, and patches containing only extra-sample background remain valid negative examples. Thus, a foreground mask defines what the model learns to predict, whereas a loss-exclusion mask defines where prediction errors contribute to training.

After training, mxcnn can export compatible TorchScript and ONNX models together with resolved training parameters and provenance.

#### Assembly of the 3D whole-sample mask collection

The 49-volume foreground/background collection comprised 19 stacks from drug-response experiments, nine sepal stacks, six CC BY 4.0 stacks from Trozzi et al. (2025), and 15 public MGX example stacks. Cotyledons and sepals were the most frequent of the ten plant-organ categories (Table S3).

The 19 drug-response stacks were collected from 6-day-old *A. thaliana* cotyledons treated with oryzalin, latrunculin B, or dimethyl sulfoxide. Images were acquired on a Leica STELLARIS upright confocal microscope with a 25×/0.95 water-immersion objective (Trozzi et al., 2026). Nine additional sepal stacks were acquired from stage-15 *A. thaliana* sepals carrying mCitrine or enhanced yellow fluorescent protein membrane signals. Three were acquired on a Leica STELLARIS 5/DMI8-CS microscope and six on a Leica TCS SP8/DMI6000B-CS microscope, using 10×/0.30 dry or 20×/0.75 immersion objectives.

We paired each image with a binary mask of the complete imaged sample. Initial masks were generated from the confocal signal using Gaussian smoothing, intensity thresholds, component-size filtering, morphological closing, 3D connectivity, and propagation of low-signal regions from a conservative sample seed. Parameters were adjusted for the heterogeneous non-cotyledon stacks. Each image-mask pair was inspected throughout the volume to confirm that the mask delineated the complete specimen across all image planes. Masks were corrected where necessary before HDF5 packaging.

Each image-mask pair was stored in a separate HDF5 file. Co-registered image and mask arrays were written in z-y-x order under /Image/Dataset/Data and /Labels/Dataset/Data, respectively. The final files contain unsigned 8-bit image and mask arrays, with mask values restricted to 0 for background and 1 for the imaged sample. The 34 source images already stored as unsigned 8-bit values were copied unchanged. For the 15 unsigned 16-bit sources, intensities were clipped at the 0.5th and 99.7th percentiles within each volume, scaled linearly to the 0 to 255 range and converted to unsigned 8-bit values. No further intensity rescaling was applied during HDF5 packaging.

The arrays were stored in compressed HDF5 format, retaining the corresponding voxel dimensions in z-y-x order.

The whole-sample masks provide supervised targets for distinguishing the imaged sample from extra-sample background. They do not identify individual cells and are distinct from loss-exclusion masks, which can be used during training with partial cell-instance annotations.

#### 2D Boundary model and Col-0 leaf example

The 2D Boundary model (Boundaries2d.pt) is a five-layer multiscale U-Net with 48 base feature channels and one sigmoid boundary-probability output. It was trained with random intensity inversion (probability 0.5) and loss exclusion enabled. The 2D training material assembled for this study includes DIC leaf images and wall annotations from the leaf-growth studies of Kalve et al. (2020) and Sizani et al. (2019), epidermal imprints and wall tracings, and annotated confocal sections.

We ran Boundaries2d.pt on the complete 2,556 × 2,045-pixel Col-0 image using the CNN Prediction process in MorphoGraphX. We used the unsigned 16-bit image from the HDF5 file at its original sampling, with input standardization enabled. We used CUDA to process 512 × 512-pixel patches, including a 32-pixel contextual border on each side, with a stride of 224 pixels. The process blended overlapping predictions and rescaled the response to the 16-bit range on the original image grid.

We selected sample Col-0 15 DAS 8 from the assembled 2D training collection for the mixed-contrast wall example. After inference, we cropped the same 1,376 × 1,060-pixel field from the input and response, starting at x = 30 and y = 280 (zero-based). The 300 × 200-pixel enlargements start at (x, y) = (125, 478) in C and (1,010, 738) in D. The input is displayed between the 0.5th and 99.5th percentiles of the complete image. The response is displayed over the complete stored range. The enlargements use the same display limits as their parent panels. The scale bars report source pixels.

#### 3D Ovule Wall model and public ovule volumes

The 3D analysis used the 3D Ovule Wall model (VijayanUNet.pt), corresponding to the public PlantSeg model confocal_3D_unet_ovules_ds2x. The network was originally trained with the pytorch-3dunet framework using *A. thaliana* ovule images from Vijayan et al. (2021). MGX had been used to generate and curate the annotations for those images (Wolny et al., 2020; Wolny, 2026). The TorchScript file is an MGX-compatible export of the publicly deposited Wolny and Cerrone checkpoint and adds a final sigmoid activation to the original network output (Wolny and Cerrone, 2023b).

The original ovule collection contained 48 annotated volumes: 39 used for training, two for validation and seven for testing. Training used a combined binary cross-entropy and Dice loss, a learning rate of 2 × 10^−4^, global Z-score normalization, 80 × 170 × 170-voxel training patches and a 20 × 40 × 40-voxel stride.

We analyzed all seven public test volumes and their corresponding segmented cell references from the PlantSeg core ovule dataset in BioImage Archive accession S-BIAD1392: N_294, N_435, N_441, N_511, N_522, N_590 and N_593 (Tofanelli et al., 2024). The fixed ovules represented several developmental stages. They were cleared in ClearSee, stained with SR2200 and imaged on an upright Leica TCS SP8 X WLL2 HyVolution 2 confocal microscope with HyD detectors and a 63×/1.30 glycerol objective. We used N_511 to set up and illustrate the workflow from prediction to volume measurement. The same fixed segmentation settings were applied to the other six volumes before reference scoring. The seven test volumes came from the same acquisition collection as the training and validation volumes.

The raw and reference arrays for N_511 measured 260 × 810 × 715 voxels in z-y-x order. For all seven volumes, calculations used the nominal dataset voxel dimensions of 0.235 × 0.150 × 0.150 µm. The dataset acquisition spacing was 0.075 × 0.075 × 0.235 µm (x, y, z). PlantSeg ds2 sampling doubles the x and y spacing and retains the original z spacing (Wolny et al., 2020). Raw and reference TIFFs were used directly from the public S-BIAD1392 release. We used the curated reference labels only for evaluation.

#### 3D Sample Mask model (MaskLight) and workflow demonstration

The lightweight 3D Sample Mask model (MaskLight.pt and MaskLight.onnx) produces a single probability channel for distinguishing the complete imaged specimen from surrounding background. We resampled each of six public ovule volumes to half resolution along each axis. We standardized each volume by subtracting its mean and dividing by the larger of its standard deviation and 0.1. The standardized data were clipped to the range from −1 to 16 and linearly encoded as unsigned 16-bit values for MGX input. The model adapter converted the stored values back to the corresponding numerical range before inference without altering the trained weights. We ran the TorchScript model using the CNN Prediction process in MorphoGraphX with a nominal patch size of 96 × 96 × 96 voxels, a stride of 64 voxels and automatic eight-voxel context padding. We converted the saved values back to the original probability range, upsampled the predictions to the input grid and applied a probability threshold of 0.5 to obtain foreground masks. For a separate surface test, we thresholded the saved half-resolution N_590 response at 0.30 of its stored range and generated a surface by marching cubes.

#### 3D inference for the ovule evaluation

For the N_511 workflow example, we opened the raw ovule volume in MorphoGraphX without intensity rescaling and ran **Stack/CNN/CNN Prediction** with the 3D Ovule Wall checkpoint (VijayanUNet.pt) in 3D on CUDA, with per-patch standardization enabled and the input voxel grid retained. Inference used 96 × 96 × 48-voxel patches (x, y, z) with a stride factor of 0.5 (effective stride 48 × 48 × 24 voxels in x, y, z) and no contextual border.

CNN wall responses were stored as unsigned 16-bit stacks and processed by Gaussian filtering followed by watershed segmentation. For the six evaluation volumes, we used the same checkpoint, patch size and segmentation settings with a stride of 48 × 48 × 24 voxels (x, y, z). We standardized each patch separately and excluded an eight-voxel border on each face before combining the predictions. Two runs per volume produced identical labels and cell volumes (Figures 4 and S2, Table S4).

#### Conversion of predictions into labels and volume measurements in the MX-CNN workflow

We fixed the settings using the N_511 workflow example before scoring the six evaluation volumes. Stack/Filters/Gaussian Blur Stack used x, y and z sigmas of 0.300, 0.300 and 0.470 µm, equivalent to 2 voxels along each axis at the nominal dataset spacing. Stack/ITK/Segmentation/ITK Watershed Auto Seeded used Level = 3,277 (0.05 × 65,535 rounded to the nearest integer), Fully connected = No and Mark Watershed Line = No. Six-neighbor connectivity was used, and the largest segment was assigned background label 0.

The nominal x, y and z voxel dimensions were set to 0.150, 0.150 and 0.235 µm. Stack/Analyses/Compute Volumes exported the physical volume of every nonzero label in µm^3^.

All resulting nonzero labels, including those touching image boundaries, were retained for reference-based scoring. N_511 provides the workflow illustration with 1,283 first-pass labels and is excluded from the six-volume evaluation summary.

For the N_511 workflow, we displayed categorical first-pass labels and full 3D label volumes on the same section at z = 108 (Figure 1). We selected N_294 as a representative volume at the six-volume median object F1 (Figure 4). Panels A–C show the largest connected reference-foreground island in its central section (z = 160), with 15 source pixels of context. For display, the contrast limits in A–C were set at the 0.5th and 99.7th intensity percentiles of the complete section. The complete section in panel D is colored by full-volume matching status. For panel H, we extracted the exposed surfaces of the same first-pass labels with the Surface Nets filter in the Visualization Toolkit, version 9.7.2. We smoothed the mesh for display and mapped the corresponding full label volume from Compute Volumes to each exposed face. For the N_511 display, we used the 0.5th and 99.7th raw intensity percentiles and the full prediction range in the displayed section.

### Quantification and statistical analysis

#### Boundary F1

We calculated boundary F1 as the harmonic mean of precision and recall:

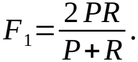

Here, P denotes precision and R denotes recall.

#### Evaluation against public cell references

Watershed segmentation parameters were fixed before scoring. We compared the completed label maps and volume measurements with the references.

Foreground agreement was measured by comparing the union of all nonzero first-pass labels with the union of all nonzero reference labels. Binary foreground Dice was calculated as:

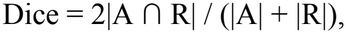

where A and R denote the automated and reference foreground masks, respectively, and vertical bars denote voxel counts.

Individual cells were matched using a Hungarian one-to-one assignment that maximized intersection over union (IoU) between predicted label i and reference label j:

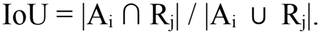

An assigned pair was counted as a true-positive match when its IoU was at least 0.5. Object precision was calculated as the number of true-positive matches divided by the number of first-pass labels, and object recall as the number of true-positive matches divided by the number of reference cells. Object F1 was the harmonic mean of precision and recall.

Geometric accuracy was assessed only among true-positive matched cells. For each matched cell, we calculated the absolute relative volume error (%):

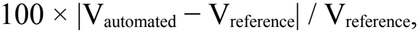

where automated cell volumes were read from Compute Volumes exports and reference cell volumes were calculated from label voxel counts using the nominal dataset voxel spacing. Only true-positive matches contributed to these geometric summaries. Cell recovery was evaluated separately using all labels.

Foreground Dice, object precision, recall, and F1 were calculated separately for each complete evaluation volume. We calculated median matched-cell IoU and median absolute relative volume error within each volume, then reported the median of the six per-volume values for each metric. N_511 was excluded from this summary. The whole-volume evaluation included all imaged tissue, including regions outside the public reference annotations in N_441 and N_522.

#### Ovule evaluation within restricted regions and review of cell boundaries

N_441 and N_522 were assessed separately using the MorphoGraphX segmentations from the six-volume evaluation (Figure 4) and a second set of segmentations generated in MorphoDynamX for boundary review (Table S10). The boundary-review run used 96 × 96 × 48-voxel patches, an eight-voxel context border and strides of 40 × 40 × 16 voxels in x, y and z. The two label sets were scored independently against the same unchanged released references. We outlined regions on the raw images after identifying gaps in reference coverage in the whole-volume comparison.

For each region, we kept the main ovule body and the confluent attachment and excluded clearly separate surrounding tissue. Raw-image boundaries were checked every 16 acquired z sections, at the final section, and every fourth section around the confluent attachment. The complete x-y field was retained from zero-based z = 320 in N_441 and z = 256 in N_522, where an anatomical separation was not supported. Region definitions were fixed before restricted scores were calculated. We treated an object as part of the region if at least 50% of its original voxel volume lay inside. The primary restricted comparison excluded reference objects touching any of the six acquisition faces. Labels were never clipped for matching.

Every prediction overlapping an eligible reference object was retained, including predictions extending beyond the region or touching an acquisition face. A prediction without eligible-reference overlap was excluded if it lay mostly outside the region, touched an acquisition face, or had more than 50% of its full volume within excluded reference objects. We scored all remaining predictions. One-to-one Hungarian matching maximized full-object 3D IoU, with IoU ≥ 0.5 qualifying as a match. Whole-image scores, region scores retaining acquisition-face reference cells, and the primary restricted scores were calculated separately. Sensitivity analyses applied the same eligibility and matching rules to boundaries contracted and expanded by 20 source x-y pixels.

The boundary review covered every acquired x-y section in six selected cases and included x-z and y-z views. Raw images and separate reference and prediction contours were compared without z projection, smoothing, interpolation or new inference. The unsigned 16-bit raw images were converted exactly to the released unsigned 8-bit intensities for display. The images were displayed over the 0 to 255 range. The review recorded cases with evidence of local reference defects, cases with evidence of oversegmentation, and uncertain cases. Reference and prediction labels were retained for scoring. In N_441, several reference interfaces crossed continuous cell interiors with no visible separating wall. To illustrate in-place correction of a false split in this volume (Figure S11), we reviewed optical and orthogonal sections, joined labels 979 and 1208 in MorphoGraphX, and compared Compute Volumes outputs before and after correction with the reference volume calculated from the voxel count.

The ovule was the unit of analysis for the six-volume evaluation. We summarized the four time points from the floral meristem descriptively. For the 40-image 2D holdout comparison, we weighted the nine source groups equally and resampled the nine paired group differences with replacement 10,000 times. The 2.5th and 97.5th percentiles gave the interval limits. The mean difference in boundary AP (holdout model minus Boundaries2d) was −0.0011 (95% group-bootstrap interval −0.0072 to 0.0059).

## Supplemental figures and tables

**Figure S1.**
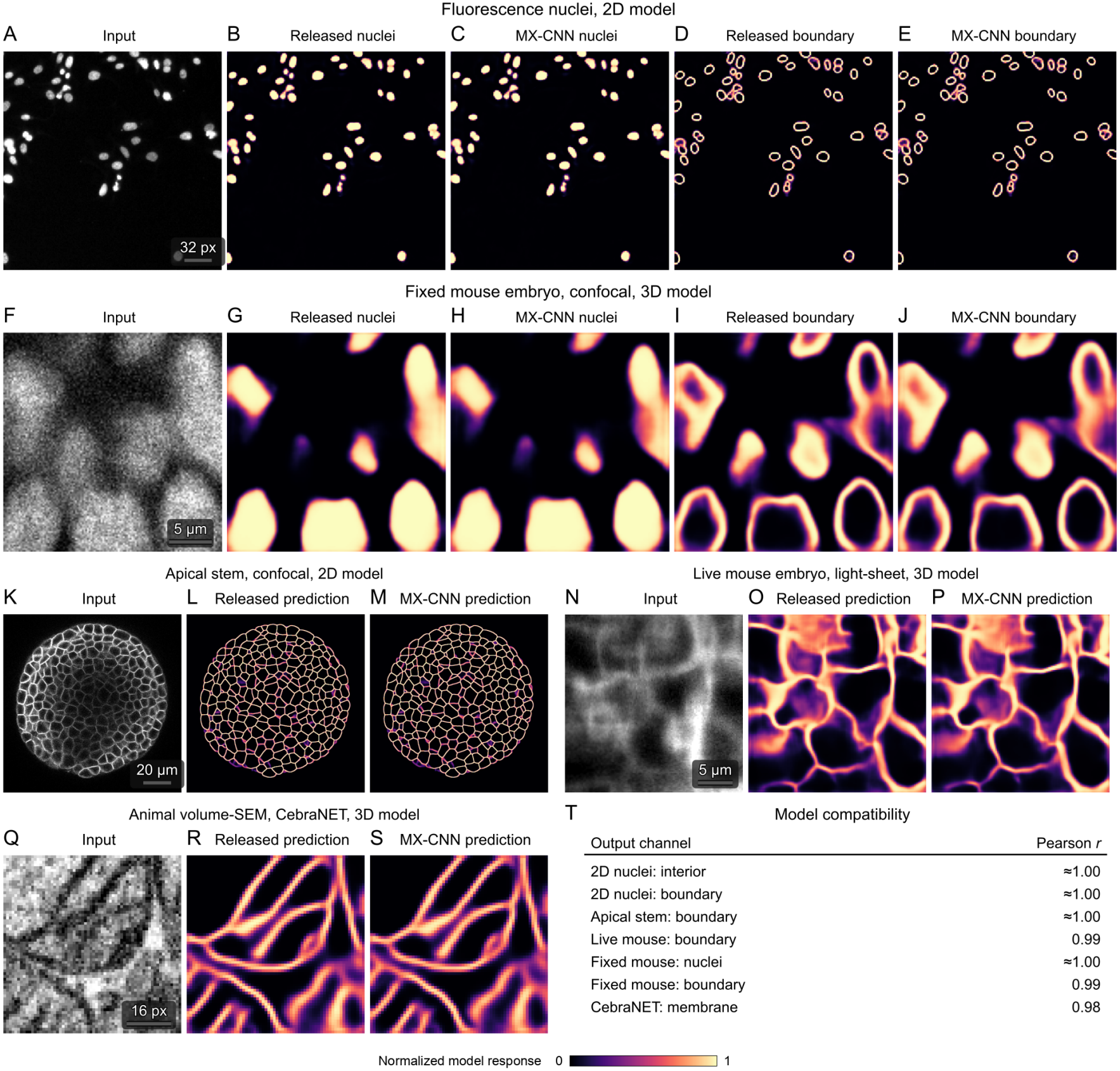
Agreement between MX-CNN and released model outputs. **(A–E)** Fluorescence nuclei, two-dimensional (2D) model. **(F–J)** Fixed mouse embryo, three-dimensional (3D) model, z = 2. Both groups show the input and paired released and MX-CNN responses for nuclear interiors and boundaries. **(K–M)** *Arabidopsis thaliana* apical stem, 2D. **(N–P)** Live mouse embryo, 3D. **(Q–S)** CebraNET, volume scanning electron microscopy, 3D. Each triplet shows the input, released prediction and MX-CNN prediction. **(T)** Pearson *r* between the MorphoDynamX predictions and the released outputs over each complete reference input. The live-mouse reference volume differs from the volume used for the membrane image (Figure 2E). Scale bars apply to each group. A, 32 pixels. F and N, 5 µm. K, 20 µm. Q, 16 pixels. Physical bars use nominal sampling from the model documentation. The models are from Pape (2022) for fluorescence nuclei, Bondarenko and Wolny (2022) for the fixed mouse embryo, Wolny and Cerrone (2023a) for the apical stem, Wolny and Bondarenko (2022) for the live mouse embryo, and Hennies (2023) for CebraNET.

**Figure S2.**
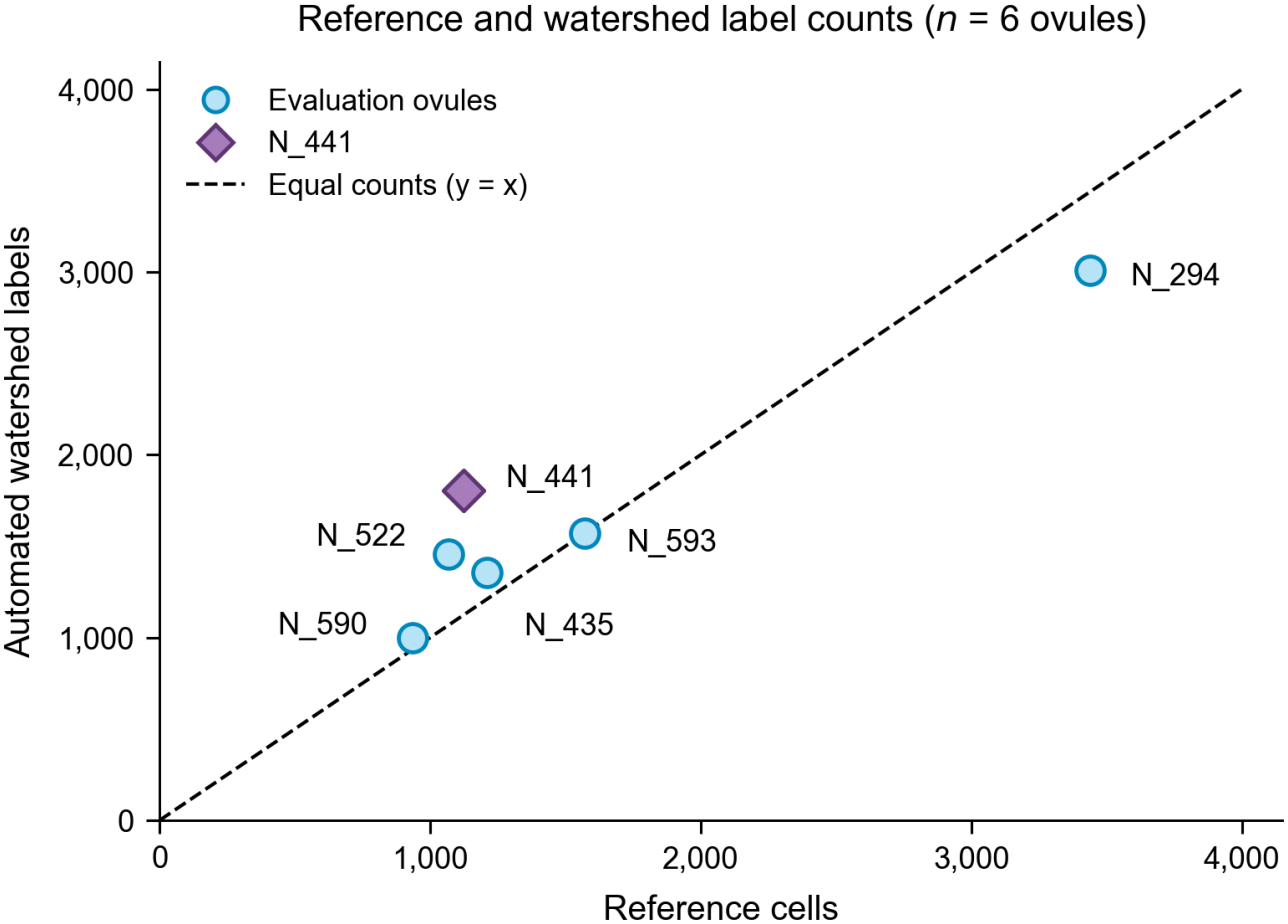
Reference-cell and watershed label counts across six held-out ovule volumes. Each point represents one complete volume. Labels give sample identifiers, and the dashed diagonal denotes equal counts. We counted the labels produced by MorphoGraphX watershed segmentation with fixed settings across all six volumes. The volumes are held out from the published model training and validation lists but come from the same acquisition collection. N_511 is excluded because it was used to choose settings and illustrate the workflow (Figure 1). In N_441 and N_522, the watershed counts include labels in tissue outside the reference annotations. We used the same labels to assess object agreement, overlap and matched-cell volume error (Figure 4).

**Figure S3.**
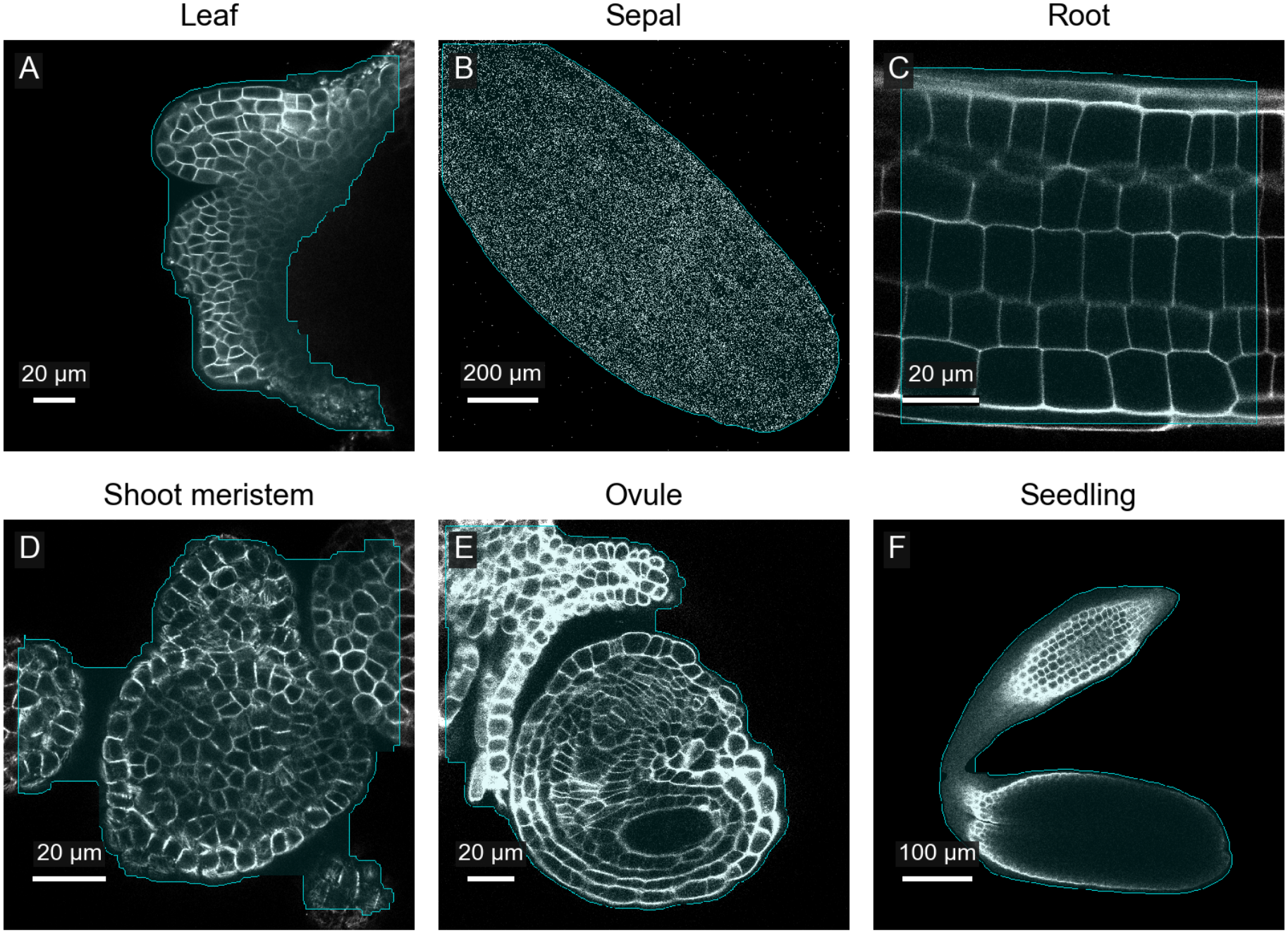
Whole-sample masks for six of the 49 confocal image stacks. Panels A–F show the central optical section of each stack at its own magnification. Cyan outlines and a transparent cyan overlay show foreground in that section. Panels show leaf1, sepal4, root1, shoot_meristem1, ovule1 and seedling1, respectively. Straight edges at the image border mark the acquisition limits. Scale bars use the recorded in-plane pixel size for each stack.

**Figure S4.**
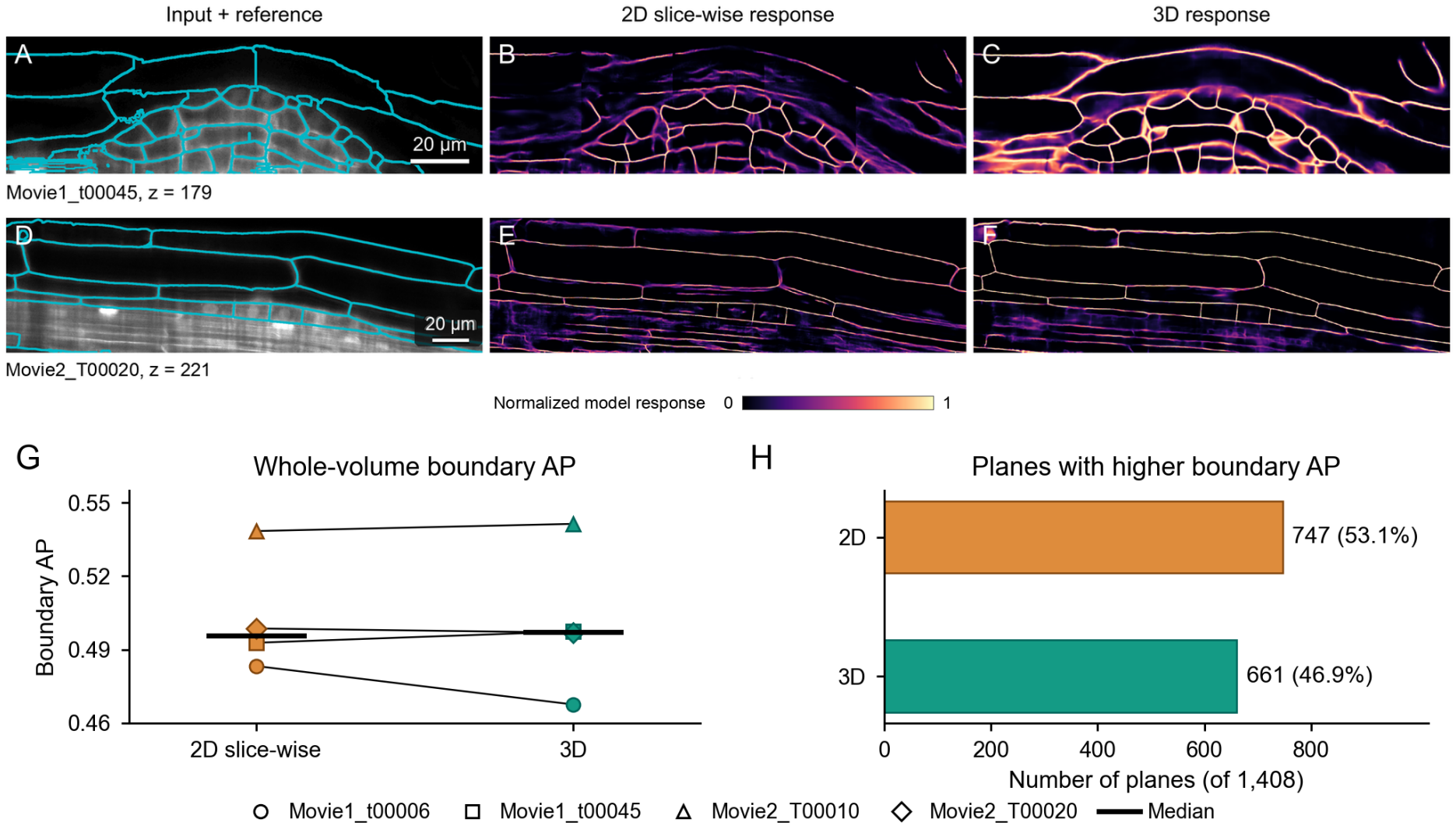
Slice-wise two-dimensional (2D) and three-dimensional (3D) boundary prediction in public *Arabidopsis thaliana* lateral-root volumes. **(A–C)** Movie1_t00045_crop at z = 179. **(D–F)** Movie2_T00020_crop at z = 221. **(A, D)** Raw light-sheet images with boundaries extracted from the public segmented references shown in cyan. **(B, E)** Cell-boundary outputs from the public 2D lateral-root model applied plane by plane through MX-CNN. **(C, F)** Outputs from the corresponding public 3D model. Prediction images were scaled between their 0.5th and 99.7th percentiles for display only. **(G)** Paired boundary average precision (AP) scores for four time points from two movies. Thin black lines connect the two scores for each volume, and bold horizontal bars show the medians. **(H)** Number of the 1,408 planes with reference boundaries across the four volumes on which each model had the higher boundary AP. Quantitative scores used the original unsigned 16-bit outputs without display scaling or thresholding. Median complete-volume boundary AP was 0.50 for 2D slice-wise inference and 0.50 for 3D inference. Plane-level AP was higher for the 2D model on 747 planes (53.1%) and for the 3D model on 661 planes (46.9%). Scale bars in A and D, 20 µm, use the published 0.1625 µm x-y sampling (Wolny et al., 2020) and apply across each row.

**Figure S5.**
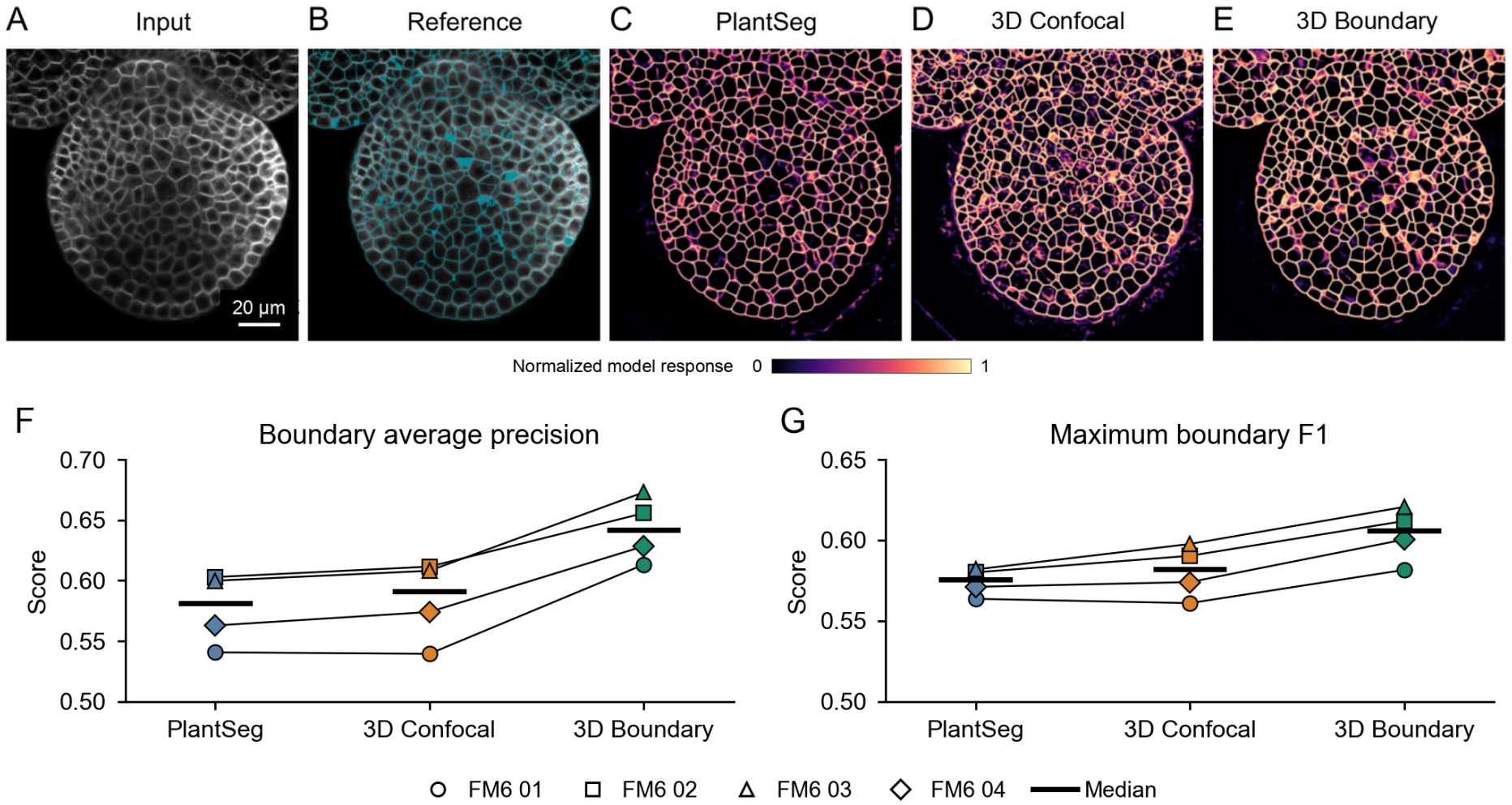
Three-dimensional (3D) convolutional neural network wall prediction in a public floral-meristem collection. **(A–E)** Zero-based section 152 of volume 04 of floral meristem FM6 (section 333 of the source stack). **(A)** Raw confocal image. **(B)** Segmented cell reference, with reference walls shown in cyan. **(C)** Public PlantSeg 3D Ovule Wall output. **(D)** 3D Confocal Boundary output. **(E)** 3D Boundary (Boundaries) output. All predictions were generated through MorphoGraphX and are shown as continuous wall responses. **(F)** Boundary average precision for the four volumes. **(G)** Maximum boundary F1 across the stored output range. Thin black lines connect scores for the same volume. Point colors identify the models, and bold horizontal bars show the medians. The 3D Boundary model had the highest scores for both metrics in all four volumes under the tested preprocessing protocols. Scale bar in A, 20 µm, applies to A–E. The four volumes show FM6 at different time points. The source coordinates and original sampling are given in Methods.

**Figure S6.**
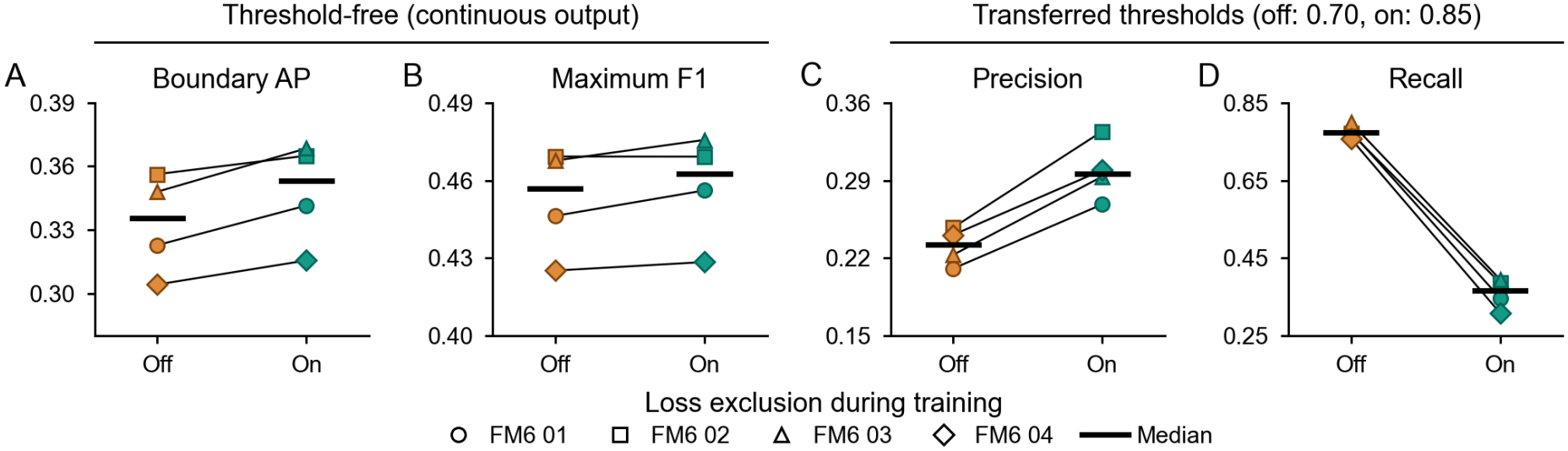
Effect of loss exclusion during training from partial labels. Two otherwise identical three-dimensional boundary networks were trained from automatically generated partial labels in N_590, with loss exclusion disabled or enabled, and were evaluated without retraining on four external floral-meristem volumes. **(A)** Boundary average precision (AP) calculated from the continuous outputs. **(B)** Maximum boundary F1 across the stored output range. Points show the scores for individual volumes. Thin black lines connect the two scores for each volume, and bold horizontal bars show the medians. **(C, D)** Precision and recall at the thresholds transferred from N_590 (off, 0.70 and on, 0.85). Median precision rose from 0.23 to 0.30 and recall fell from 0.77 to 0.37. Median boundary AP was 0.34 without exclusion and 0.35 with exclusion. Median maximum boundary F1 was 0.46 under both settings. Table S6 reports precision, recall and F1 at the transferred thresholds. Each training condition was represented by one training run.

**Figure S7.**
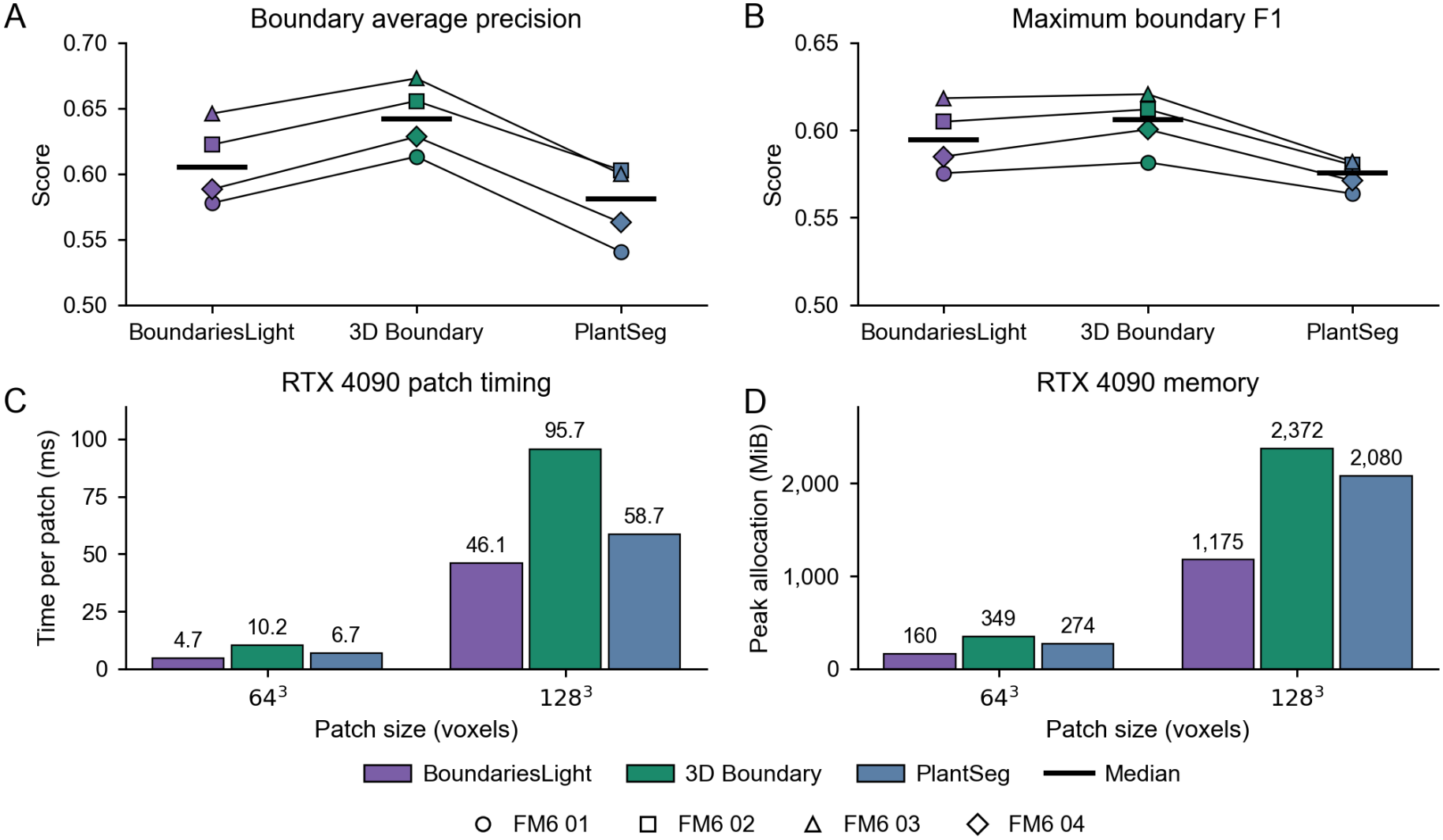
Accuracy, inference time and memory use of BoundariesLight. **(A, B)** Paired volume-level boundary average precision and maximum boundary F1 with the inference settings used in MorphoGraphX at four time points in the same floral meristem (FM6). We used the BoundariesLight checkpoint selected on validation data (epoch 902) in all four panels. Thin black lines connect the scores for each volume. Bold horizontal bars show the medians. Boundary-model patches were 64^3^ with stride 32 and padding 8, without physical resampling. PlantSeg used its recorded anisotropic patch geometry. **(C, D)** Median inference time and peak allocated memory from separate patch tests on an RTX 4090 with PyTorch 2.6.0. After two warm-ups, we timed seven runs on 64^3^-voxel patches and five on 128^3^-voxel patches. The resource measurements describe inference on individual patches. Accuracy was evaluated separately with the 64^3^ boundary-model protocol in A and B. Loading, transfers, application overhead, and driver context are excluded. Memory is reported in mebibytes (MiB).

**Figure S8.**
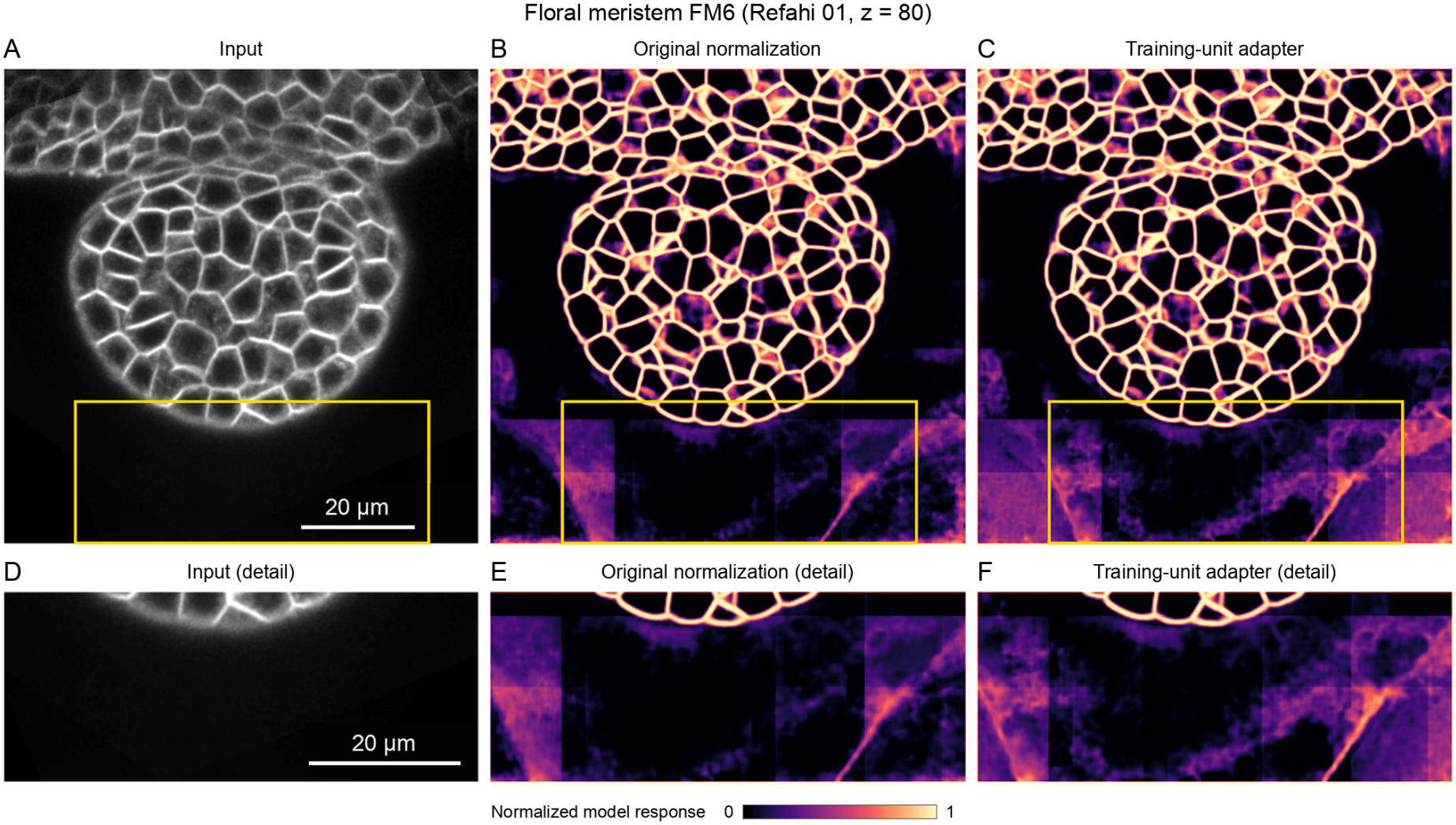
Patch-associated background responses in BoundariesLight predictions of a floral meristem. Volume 01 of floral meristem FM6 (Refahi 01) at z = 80. **(A–C)** Input, response with the original BoundariesLight export, and response with the adapter that restores training intensity units. Both runs used the same trained weights. **(D–F)** The same lower-field crop for each panel (x = 64:384, y = 300:428), indicated by yellow rectangles above. Both runs used the original image sampling, 128^3^-voxel patches, stride 64 and padding 8. Input standardization was disabled. Raw display limits are the 1st and 99.5th percentiles of the full input plane and are shared between A and D. Each response is displayed over its own full 16-bit intensity range. Scale bars in A and D, 20 µm, apply across the corresponding row.

**Figure S9.**
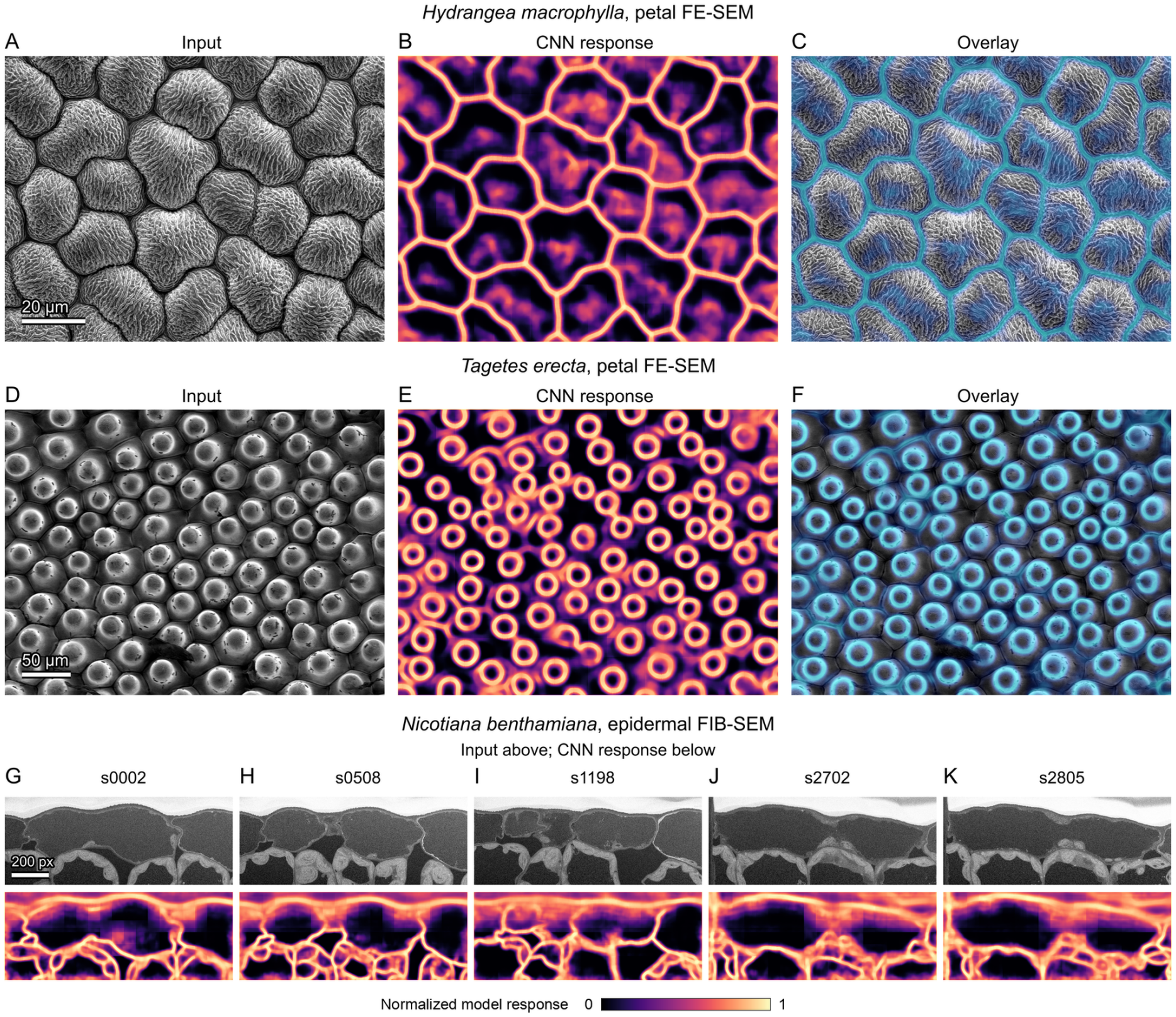
Two-dimensional (2D) convolutional neural network responses in plant scanning electron microscopy (SEM) images. **(A–C)** *Hydrangea macrophylla* petal field-emission SEM input (Figure 2I), continuous 2D Boundary response and cyan response overlay. **(D–F)** The corresponding sequence for *Tagetes erecta* petals. The surface images are from the NanoSuit collection of Takehara et al. (2019) (Creative Commons Attribution 4.0). We removed the instrument footers and show each complete 1,280 × 960-pixel image field. Scale bars are 20 µm in A and 50 µm in D. Each value was taken from the original instrument bar and applies across its row. **(G–K)** Five *Nicotiana benthamiana* focused ion beam SEM (FIB-SEM) planes from the Electron Microscopy Public Image Archive (EMPIAR), accession EMPIAR-12659 (Hurník Konečná et al., 2026), ordered s0002, s0508, s1198, s2702 and s2805, with each input above its corresponding response. Scale bar in G, 200 source pixels, applies to all five pairs. We generated all responses with Boundaries2d.pt without retraining. Responses were normalized for display as described in Methods. The color key shows the display scale. The response follows visible cell interfaces in *Hydrangea* and highlights circular surface relief in *Tagetes.* FIB-SEM responses retain blur and residual tiling. We assessed the SEM responses visually because the images lacked reference cell boundaries. The five FIB-SEM planes come from one volume whose annotations mark the acquisition region.

**Figure S10.**
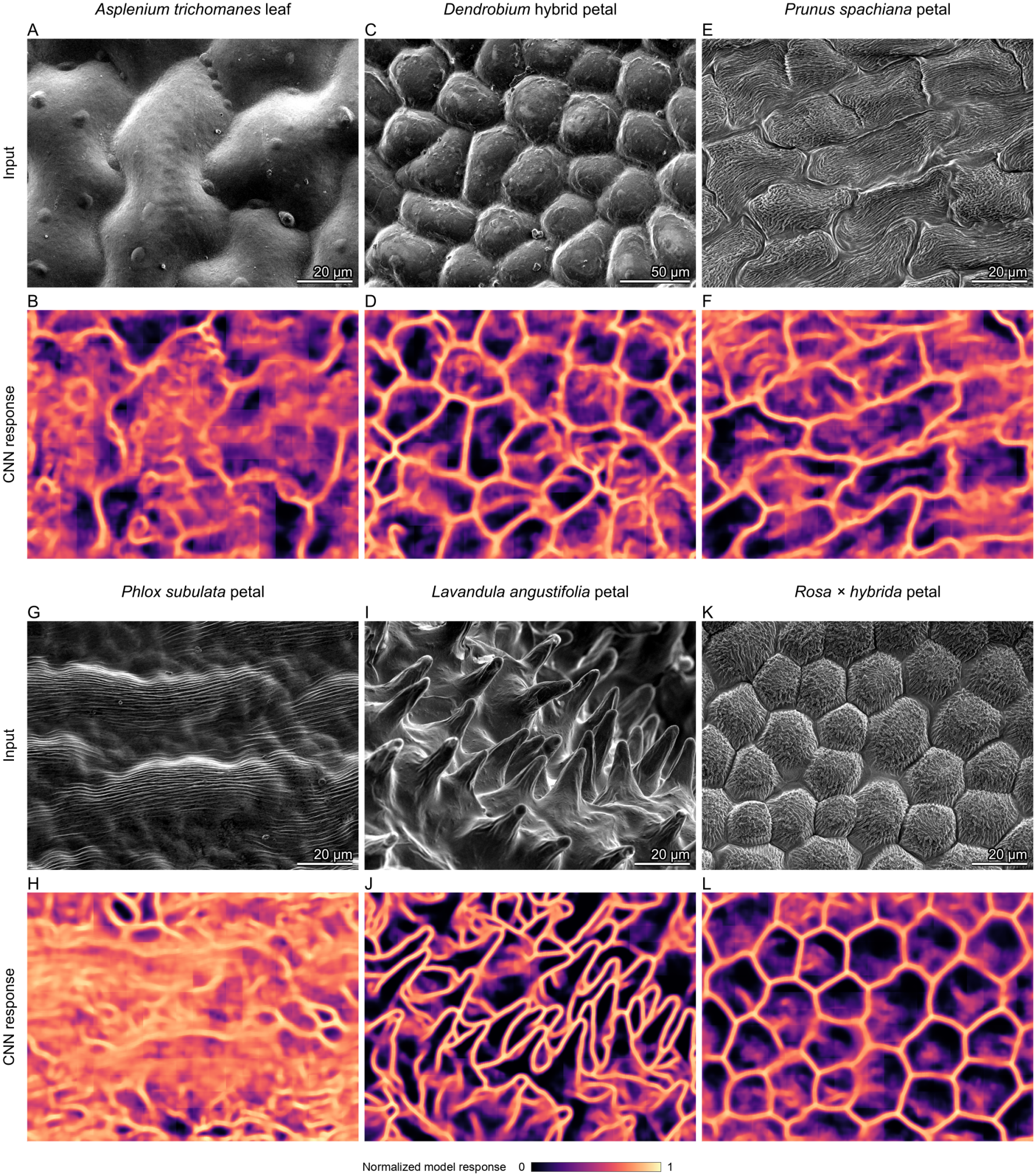
Fixed-setting comparison across six plant scanning electron microscopy fields. Input and convolutional neural network response pairs show **(A, B)** *Asplenium trichomanes* leaf, **(C, D)** *Dendrobium* Snow baby × Snow angel cv. Angel petal, **(E, F)** *Prunus spachiana* f. *spachiana* petal, **(G, H)** *Phlox subulata* petal, **(I, J)** *Lavandula angustifolia* petal and **(K, L)** *Rosa* × *hybrida* petal. Images are from Takehara et al. (2019) (Creative Commons Attribution 4.0). We selected the six fields with the file suffix _3.tif before inference. We ran Boundaries2d.pt with unchanged weights and identical settings at the original pixel sampling. Only instrument footers were removed. Scale bars are 50 µm in C and 20 µm in the other inputs. Each bar also applies to the matched response. Input contrast uses the 1st and 99th percentiles. Responses use the saved unsigned 16-bit range. No spatial filtering or manual correction was applied. The responses ranged from diffuse signal to distinct surface contours, including those on the *Lavandula* petal (Figure 2K–L). We assessed all six fields visually because they lacked reference cell boundaries.

**Figure S11.**
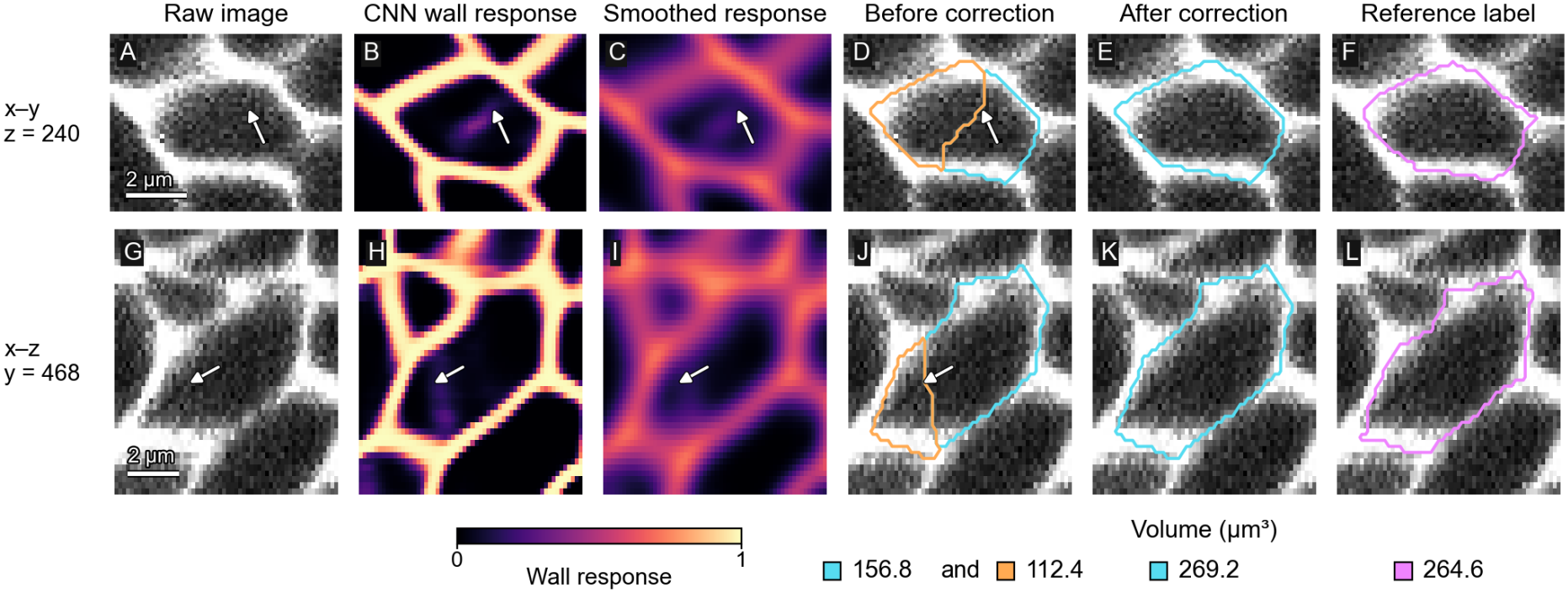
Correcting a false split in an ovule cell. **(A–F)** Acquired x-y section (z = 240) of ovule N_441. **(G–L)** Orthogonal x-z section (y = 468). **(A, G)** Raw confocal image. **(B, H)** CNN wall response. **(C, I)** Gaussian-smoothed response. The response panels share a display scale. **(D, J)** Watershed labels 979 (cyan) and 1208 (orange). **(E, K)** Label 979 after correction in MorphoGraphX. **(F, L)** Released reference label 590 (magenta). Arrows mark the position of the false boundary. Volumes are for the full 3D labels. Scale bars in A and G, 2 µm, apply across each row.

**Table S1.** Convolutional neural network (CNN) models and exports in the MX-CNN workflow. Each two-dimensional (2D) or three-dimensional (3D) model is identified by its task and filename. Model files and checksums are provided in the companion Zenodo deposit. “Compatible model” denotes a model supplied for use without quantitative evaluation in this study. Source citations identify training datasets or model families.

| Manuscript name | Checkpoint file | Dimension; outputs | Training domain and provenance | Use or evaluation in this study |
|---|---|---|---|---|
| 2D Lateral-root Boundary | unet2d-lateral-root-lightsheet.pytorch; MorphoGraphX (MGX)-compatible adapter | 2D; one cell-boundary channel | Public PlantSeg U-Net trained on light-sheet images of *Arabidopsis thaliana* lateral-root primordia (Wolny, 2023) | Slice-wise comparison across four public volumes (Figure S4 and Table S2); separate MX-CNN crop illustration (Figure 2C–D) |
| 3D Lateral-root Boundary | torchscript_tracing.pt; MGX-compatible adapter | 3D; one cell-boundary channel | Public PlantSeg 3D U-Net trained on light-sheet images of *Arabidopsis thaliana* lateral-root primordia (Wolny and Cerrone, 2022) | 3D comparison across four public test volumes (Figure S4 and Table S2) |
| 3D Meristem Multiclass | WillisUNet.pt; WillisUNet.onnx | 3D; foreground, seed and boundary channels | Eschweiler-Stegmaier framework (Eschweiler et al., 2019); *Arabidopsis thaliana* shoot-apical-meristem data from Willis et al. (2016) | Compatible model |
| 3D Ovule Wall | VijayanUNet.pt; VijayanUNet.onnx | 3D; one wall channel | pytorch-3dunet; *Arabidopsis thaliana* ovule data from Vijayan et al. (2021) | MX-CNN inference, Insight Toolkit (ITK) watershed segmentation and volume measurement (Figure 1); six-volume reference agreement (Figure 4 and Table S4), with label counts (Figure S2); floral-meristem comparison (Figure S5 and Table S5) |
| 3D Combined Plant Wall | BasselCombinedUNet.pt; BasselCombinedUNet.onnx | 3D; one wall channel | pytorch-3dunet trained on plant confocal datasets (Duran-Nebreda et al., 2023; Vijayan et al., 2022; Willis et al., 2016) | Compatible model |
| 3D Nuclei | NucleiUNet.pt; NucleiUNet.onnx | 3D; one nuclei channel | pytorch-3dunet/GoNuclear; 3D plant-nuclei model (Vijayan et al., 2024) | Compatible model |
| 3D Ovule Nuclei/Envelope | GoNuclear/VijayanNuclei.pt; GoNuclear/VijayanNuclei.onnx | 3D; nuclear-center and nuclear-envelope channels | PlantSeg/pytorch-3dunet; *Arabidopsis thaliana* plant-nuclei model from Vijayan et al. (2024) | Compatible model |
| 2D Boundary | Boundaries2d.pt; Boundaries2d.onnx | 2D; one boundary-probability channel | Companion mxcnn 48-feature multiscale 2D U-Net trained with intensity-inversion augmentation on cleared-leaf DIC images (Kalve et al., 2020; Sizani et al., 2019), epidermal imprints (Trozzi et al., 2025), and annotated confocal sections | Col-0 leaf example (Figure 3), matched-format numerical test and qualitative surface scanning electron microscopy (SEM) and focused ion beam scanning electron microscopy (FIB-SEM) examples (Figures 2I–L, S9, and S10, Table S2) |
| 3D Confocal Boundary | Confocal.pt; Confocal.onnx | 3D; one boundary-probability channel | Companion mxcnn 3D attention U-Net trained on plant confocal cell-wall datasets | Matched-format numerical test and MGX TorchScript inference (Table S2); floral-meristem comparison (Figure S5 and Table S5) |
| 3D Boundary | Boundaries.pt; Boundaries.onnx (15.4M-parameter attention U-Net evaluated in this study) | 3D; one boundary-probability channel | Companion mxcnn attention U-Net trained with intensity-inversion augmentation on Willis naphthylphthalamic acid-treated *Arabidopsis thaliana* shoot-apical-meristem stacks (Willis et al., 2016), Vijayan *A. thaliana* ovule data (Vijayan et al., 2021) and tomato shoot-apical-meristem data from Kierzkowski et al. (2012); trained with loss exclusion disabled | External floral-meristem comparison (Figure S5 and Table S5) |
| 3D Lightweight Sample Mask (MaskLight) | MaskLight.pt; MaskLight.onnx | 3D; one whole-sample foreground channel | Companion mxcnn SampleMaskNet trained from existing confocal cell-label data converted to whole-sample foreground targets | MGX workflow demonstration on six public ovule volumes (Table S2) |
| 2D Fluorescence Nuclei | weights-torchscript.pt; orientation .pt adapter | 2D; foreground- and nuclear-boundary-probability channels | Public BioImage.IO model trained on the 2018 Data Science Bowl nucleus-segmentation collection; Creative Commons Attribution 4.0 (CC BY 4.0) (Pape, 2022; Caicedo et al., 2019) | MX-CNN compatibility and named multi-output test (Figure S1 and Table S2) |
| 3D Mouse-embryo Boundary | torchscript_tracing.pt; intensity and orientation .pt adapter | 3D; one cell-boundary-probability channel | Public BioImage.IO model trained on live light-sheet images of developing mouse embryos; MIT license (Wolny and Bondarenko, 2022; Bondarenko et al., 2023) | MX-CNN compatibility on the released test volume (Figure S1 and Table S2); separate MX-CNN membrane illustration (Figure 2E–F) |
| 3D Volume-SEM Membrane (CebraNET) | weights.torchscript; orientation .pt adapter | 3D; one membrane-probability channel | Public BioImage.IO model trained on human HeLa-cell FIB-SEM data; CC BY 4.0 (Hennies, 2023; Hennies et al., 2023) | MX-CNN compatibility test on the released animal-cell test cube (Figure S1 and Table S2) |
| 2D *Arabidopsis thaliana* Apical-stem Boundary | torchscript_tracing.pt; orientation .pt adapter | 2D; one cell-boundary-probability channel | Public BioImage.IO model trained on *Arabidopsis thaliana* apical-stem confocal z-slices; MIT license (Wolny and Cerrone, 2023a) | MX-CNN compatibility test on the released 512 × 512-pixel test image (Figures 2 and S1, Table S2) |
| 3D Fixed-mouse Nuclei/Boundary | torchscript_tracing.pt; intensity and orientation .pt adapter | 3D; nuclei- and nuclear-boundary-probability channels | Public BioImage.IO model trained on fixed mouse-embryo confocal images; MIT license (Bondarenko and Wolny, 2022) | MX-CNN two-channel compatibility on the released test volume (Figure S1 and Table S2); separate MX-CNN nucleus-foreground illustration (Figure 2G–H) |
| 3D Lightweight Boundary | BoundariesLight.pt; BoundariesLight.onnx; BoundariesLight_input_units_adapter.pt | 3D; one boundary channel | 16-feature attention U-Net with a validation-selected checkpoint from epoch 902. Cohorts from Kierzkowski et al. (2012), Willis et al. (2016) and Vijayan et al. (2021) | MGX-protocol benchmark and separate per-patch resource measurements (Figure S7; Tables S7–S8); background responses in the full floral-meristem volume (Figure S8) |
| 2D Boundary (holdout check) | Boundaries2D.pt (holdout checkpoint); Boundaries2D_zscore_adapter.pt | 2D; one boundary channel | Companion mxcnn 48-feature, five-layer multiscale 2D U-Net (validation-selected epoch 738) trained on 197 images with 40 held-out evaluation images from the curated 2D collection | 40-image evaluation and full-field workflow execution (Table S2 and Methods) |
| 3D Boundary (multiscale, ~0.5 µm) | Boundaries.pt; Boundaries.onnx | 3D; one boundary-probability channel | Companion mxcnn 32-feature multiscale 3D network trained at ~0.5 µm voxel spacing on Kierzkowski et al. (2012), Willis et al. (2016) and Vijayan et al. (2021) (with loss exclusion) | Compatible model |
| 3D Fine Boundary (multiscale, ~0.25 µm) | BoundariesFine.pt; BoundariesFine.onnx | 3D; one boundary-probability channel | Companion mxcnn 32-feature multiscale 3D network trained at ~0.25 µm voxel spacing on Kierzkowski et al. (2012), Willis et al. (2016) and Vijayan et al. (2021) (with loss exclusion) | Compatible model |
| 3D Sample Mask (multiscale, ~0.5 µm) | Mask.pt; Mask.onnx | 3D; one whole-sample foreground channel | Companion mxcnn 32-feature multiscale 3D network trained at ~0.5 µm voxel spacing on Kierzkowski et al. (2012) and Willis et al. (2016) | Compatible model |
| 3D Nuclei (multiscale) | Nuclei.pt; Nuclei.onnx | 3D; one nuclear-foreground channel | Companion mxcnn 32-feature multiscale 3D network trained on NucVerse3D and Vijayan et al. (2024) data (Vergara et al., 2026; Vijayan et al., 2024) | Compatible model |
| 3D GoNuclear (two-channel) | GoNuclear/GoNuclear.pt | 3D; nuclear-center and nuclear-envelope channels | Companion mxcnn two-channel 3D attention U-Net trained for the GoNuclear pipeline (Vijayan et al., 2024) | Compatible model |
| 3D Gradient Field (nuclei) | GradientField/GradientField.pt | 3D; nucleus probability and three center-vector channels | Companion mxcnn NucVerse3D-style 3D center-vector network for nuclear segmentation (Vergara et al., 2026; Vijayan et al., 2024) | Compatible model |
| 3D Gradient Flow (cells and nuclei) | GradientFlow/GradientFlowCells.pt; GradientFlow/GradientFlowNuclei.pt | 3D; cell or nucleus probability and three flow channels | Companion mxcnn Cellpose-style 3D flow networks for cells and nuclei (Stringer et al., 2021; Kierzkowski et al., 2012; Willis et al., 2016; Vijayan et al., 2021; Vijayan et al., 2024) | Compatible models |

The boundary and whole-sample mxcnn models evaluated here each return one channel. Other compatible models can provide multiple channels, including gradient-flow outputs (Table 1).

**Table S2.**
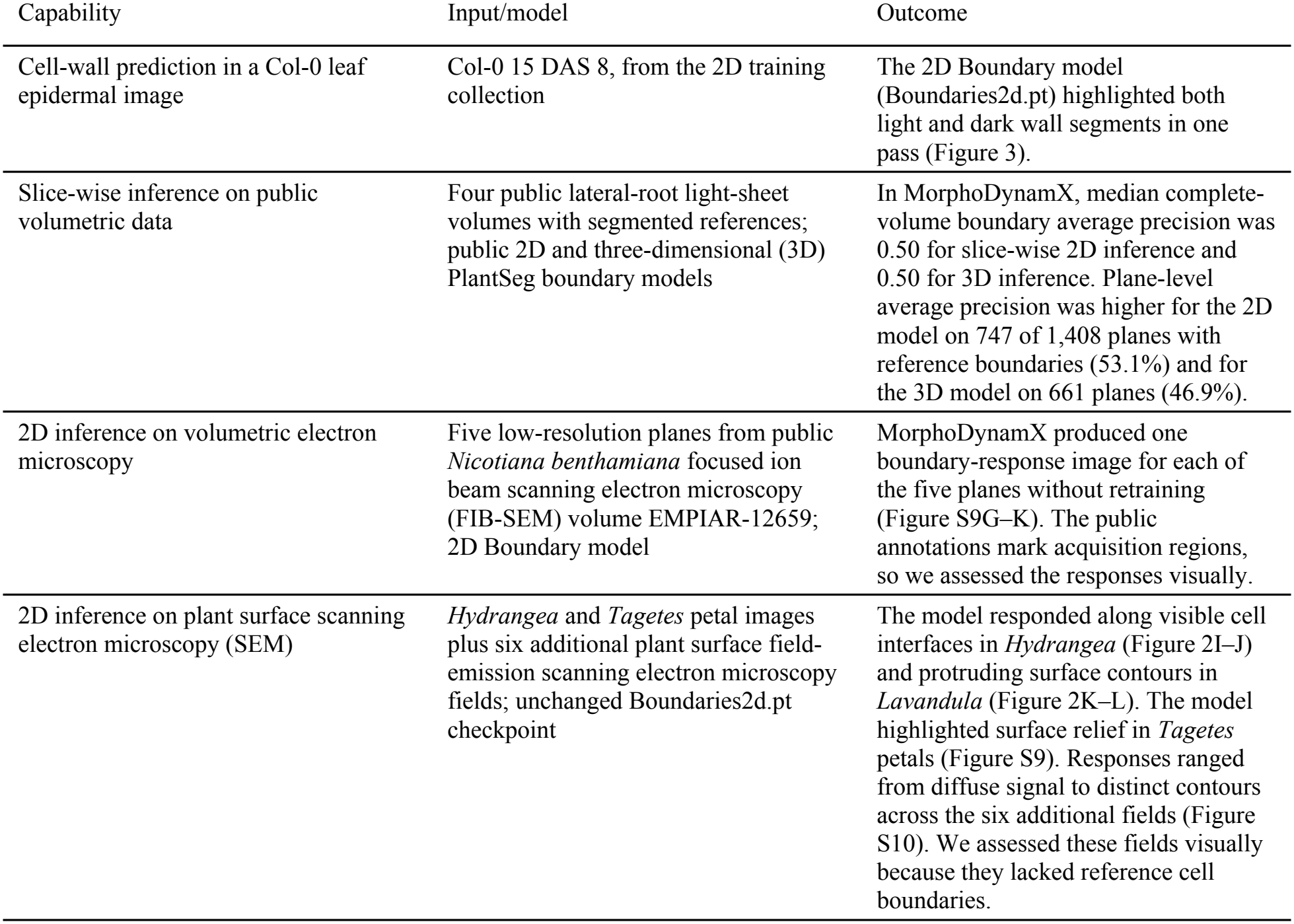
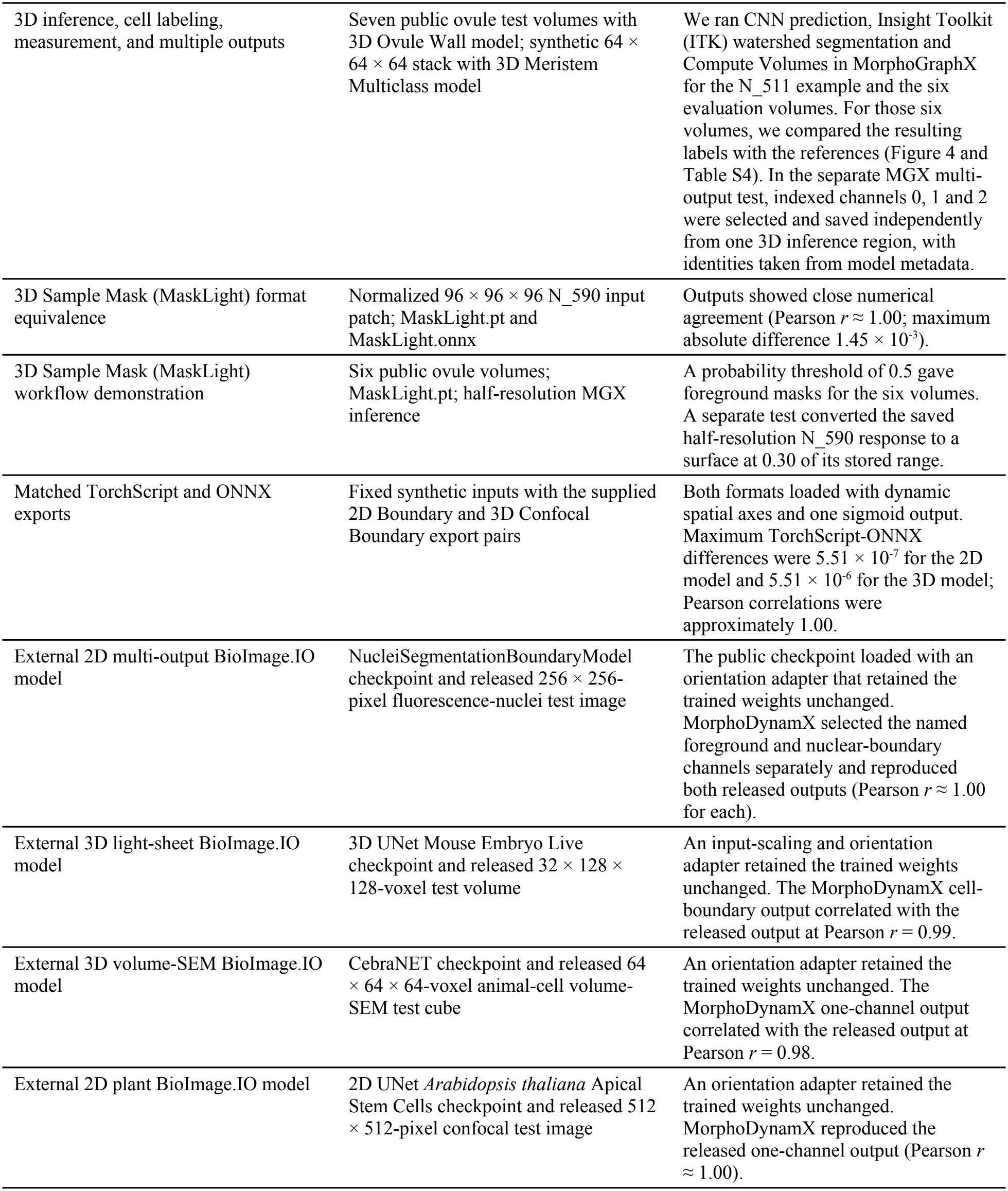
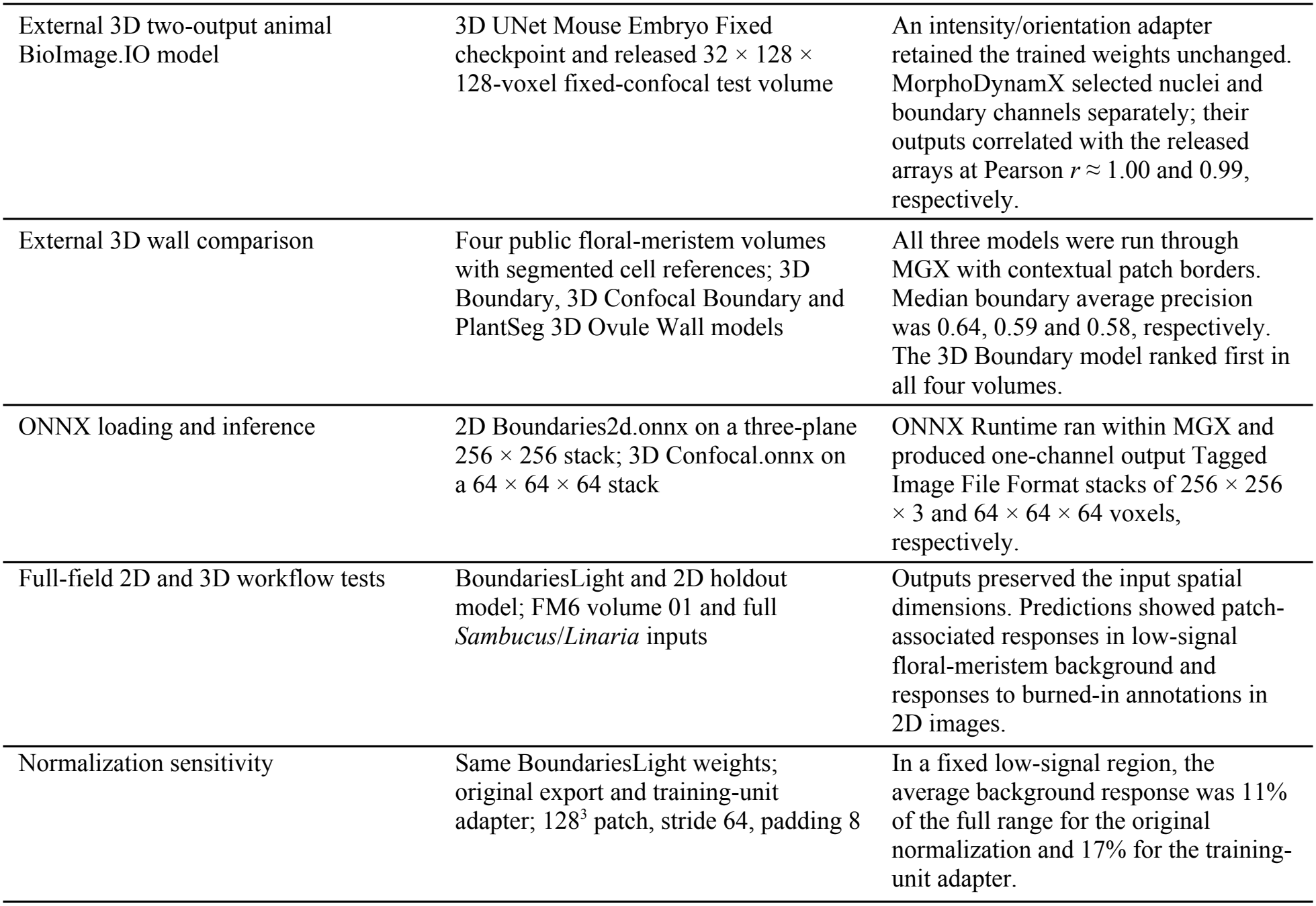
Tests of MX-CNN inference and model compatibility. We tested two-dimensional (2D) and three-dimensional (3D) convolutional neural networks (CNNs) in MorphoGraphX (MGX) and MorphoDynamX. The native TorchScript and Open Neural Network Exchange (ONNX) tests used the MX-CNN inference interface. The five model-zoo comparisons and the lateral-root volume comparison used MorphoDynamX. Matched-format tests used PyTorch 2.11.0, ONNX 1.19.1 and ONNX Runtime 1.22.1.

**Table S3.** Composition of the three-dimensional whole-sample foreground/background training collection. Each Hierarchical Data Format version 5 file contains one co-registered unsigned 8-bit confocal image and binary whole-sample mask in z-y-x order. Masks use 0 for extra-sample background and 1 for the complete imaged sample. The source-data inventory gives the sample identifiers, array dimensions and voxel spacing. The collection supplies whole-sample foreground/background targets rather than cell-instance annotations.

| Organ category | Image/mask pairs |
|---|---|
| Cotyledon | 25 |
| Sepal | 11 |
| Flower | 2 |
| Leaf | 2 |
| Root | 2 |
| Seedling | 2 |
| Shoot meristem | 2 |
| Gynoecium | 1 |
| Ovule | 1 |
| Radicle | 1 |
| **Total** | **49** |

**Table S4.** Agreement between automated MX-CNN labels and reference cells in public ovule volumes. F1 is the harmonic mean of object precision and recall. Foreground (FG) overlap is summarized by the Dice score. We used the Hungarian assignment to maximize three-dimensional (3D) intersection over union (IoU) in one-to-one matching. IoU ≥ 0.5 defined a true-positive match. Matched-cell IoU and absolute relative volume error are medians within each volume among true-positive matches. Automated volumes come from MorphoGraphX Compute Volumes exports at the nominal dataset voxel spacing. The summary is the median across the six evaluation volumes. N_511 serves as the workflow example. Dashes indicate where a metric was omitted for this volume. N_441 and N_522 contain imaged tissue outside the public reference annotation.

| Volume | Role | Ref. cells | First-pass labels | FG Dice | Precision | Recall | F1 | Matched-cell IoU | Abs. rel. volume error (%) |
|---|---|---|---|---|---|---|---|---|---|
| N_294 | Scoring | 3,438 | 3,008 | 0.99 | 0.95 | 0.83 | 0.89 | 0.90 | 3.10 |
| N_435 | Scoring | 1,211 | 1,356 | 0.99 | 0.86 | 0.96 | 0.91 | 0.92 | 1.55 |
| N_441 | Scoring | 1,124 | 1,805 | 0.81 | 0.58 | 0.93 | 0.71 | 0.93 | 1.19 |
| N_522 | Scoring | 1,069 | 1,456 | 0.90 | 0.70 | 0.96 | 0.81 | 0.92 | 1.23 |
| N_590 | Scoring | 936 | 998 | 0.99 | 0.89 | 0.95 | 0.92 | 0.90 | 2.60 |
| N_593 | Scoring | 1,572 | 1,571 | 0.99 | 0.90 | 0.90 | 0.90 | 0.90 | 2.61 |
| **Median** | - | - | - | **0.99** | **0.87** | **0.94** | **0.89** | **0.91** | **2.08** |
| N_511 | Example | 1,063 | 1,283 | - | - | - | - | - | - |

**Table S5.** Three-dimensional convolutional neural network (CNN) wall prediction in four public floral-meristem volumes. The four volumes show one meristem, FM6, at different time points. Boundary average precision (AP) was calculated from each continuous MorphoGraphX output against cell walls extracted from the segmented reference. Maximum F1 is the highest score across thresholds in the stored unsigned 16-bit output range.

| Volume | PlantSeg AP | PlantSeg max F1 | Confocal AP | Confocal max F1 | Boundaries AP | Boundaries max F1 |
|---|---|---|---|---|---|---|
| 01 | 0.54 | 0.56 | 0.54 | 0.56 | 0.61 | 0.58 |
| 02 | 0.60 | 0.58 | 0.61 | 0.59 | 0.66 | 0.61 |
| 03 | 0.60 | 0.58 | 0.61 | 0.60 | 0.67 | 0.62 |
| 04 | 0.56 | 0.57 | 0.57 | 0.57 | 0.63 | 0.60 |
| **Median** | **0.58** | **0.58** | **0.59** | **0.58** | **0.64** | **0.61** |

**Table S6.** Exclusion-mask comparison on external floral-meristem volumes. Two three-dimensional boundary networks with the same architecture were trained from automatically generated partial labels in N_590, with loss exclusion disabled or enabled. One threshold per network (0.70 with exclusion disabled and 0.85 with exclusion enabled) was selected on the N_590 calibration block and transferred to the four external volumes. Boundary average precision (AP) and maximum boundary F1 were calculated from the continuous outputs. We calculated precision, recall and F1 at the transferred thresholds. The per-volume scores are provided in Data S1.csv within the companion Zenodo source-data archive.

| Training exclusion | Median boundary AP | Median maximum boundary F1 | Median calibrated precision | Median calibrated recall | Median calibrated F1 |
|---|---|---|---|---|---|
| Off | 0.34 | 0.46 | 0.23 | 0.77 | 0.36 |
| On | 0.35 | 0.46 | 0.30 | 0.37 | 0.32 |

**Table S7.**
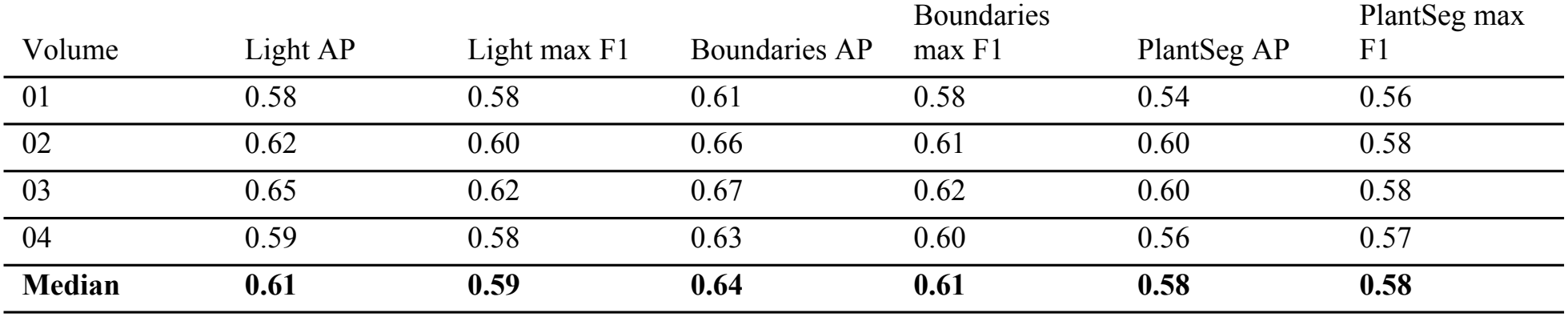
BoundariesLight benchmark on four floral-meristem volumes. The Light columns report scores for the BoundariesLight checkpoint selected on validation data (epoch 902). We evaluated this checkpoint in MorphoGraphX using 64^3^-voxel patches. Boundary average precision (AP) summarizes prediction agreement. Maximum F1 is the highest boundary F1 across thresholds. The final checkpoint (epoch 1,000) gave virtually identical scores (median AP 0.61, maximum F1 0.59).

| Volume | Light AP | Light max F1 | Boundaries AP | Boundaries max F1 | PlantSeg AP | PlantSeg max F1 |
|---|---|---|---|---|---|---|
| 01 | 0.58 | 0.58 | 0.61 | 0.58 | 0.54 | 0.56 |
| 02 | 0.62 | 0.60 | 0.66 | 0.61 | 0.60 | 0.58 |
| 03 | 0.65 | 0.62 | 0.67 | 0.62 | 0.60 | 0.58 |
| 04 | 0.59 | 0.58 | 0.63 | 0.60 | 0.56 | 0.57 |
| **Median** | **0.61** | **0.59** | **0.64** | **0.61** | **0.58** | **0.58** |

**Table S8.** Controlled inference resource measurements. 32-bit floating-point precision, batch size of one, RTX 4090 and Intel Core i9-13900K, PyTorch 2.6.0. Central processing unit (CPU) timings use four software threads. We measured inference time and peak allocated graphics processing unit (GPU) memory for one patch at a time. Memory is reported in mebibytes (MiB) and excludes context and application overhead.

| Model | Patch side (voxels) | GPU median (ms) | CPU median (ms) | GPU allocated (MiB) |
|---|---|---|---|---|
| BoundariesLight | 64 | 4.7 | 164.8 | 159.8 |
| Boundaries | 64 | 10.2 | 567.6 | 349.2 |
| PlantSeg | 64 | 6.7 | 287.9 | 273.9 |
| BoundariesLight | 128 | 46.1 | 2,106.0 | 1,174.8 |
| Boundaries | 128 | 95.7 | 5,242.2 | 2,372.3 |
| PlantSeg | 128 | 58.7 | 2,507.8 | 2,080.1 |

**Table S9.**
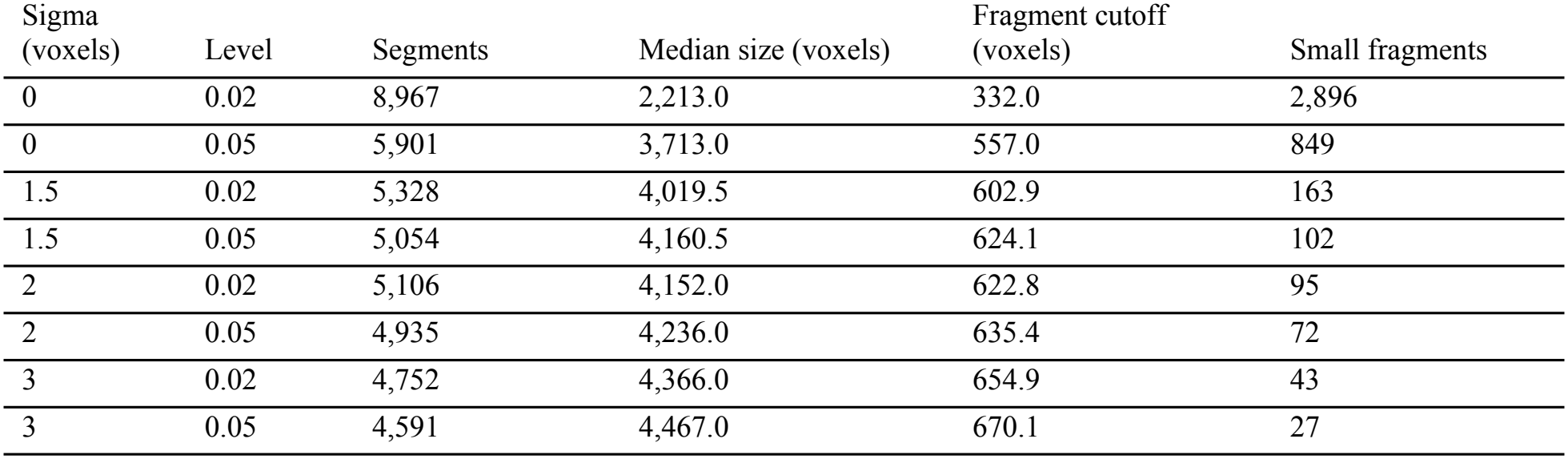
Gaussian blurring and fixed-level watershed segmentation. All eight conditions used the same Boundaries.pt prediction of the complete shoot-meristem volume. Counts exclude the largest segment, assigned to background. For each run, the cutoff was 15% of the median size of the remaining segments. We counted segments smaller than the cutoff as small fragments. Native MorphoGraphX watershed runs reproduced the same label partitions on the corresponding inputs. Settings are specified in Methods.

| Sigma (voxels) | Level | Segments | Median size (voxels) | Fragment cutoff (voxels) | Small fragments |
|---|---|---|---|---|---|
| 0 | 0.02 | 8,967 | 2,213.0 | 332.0 | 2,896 |
| 0 | 0.05 | 5,901 | 3,713.0 | 557.0 | 849 |
| 1.5 | 0.02 | 5,328 | 4,019.5 | 602.9 | 163 |
| 1.5 | 0.05 | 5,054 | 4,160.5 | 624.1 | 102 |
| 2 | 0.02 | 5,106 | 4,152.0 | 622.8 | 95 |
| 2 | 0.05 | 4,935 | 4,236.0 | 635.4 | 72 |
| 3 | 0.02 | 4,752 | 4,366.0 | 654.9 | 43 |
| 3 | 0.05 | 4,591 | 4,467.0 | 670.1 | 27 |

**Table S10.** Region-restricted agreement with released ovule references. We analyzed the MorphoGraphX labels from the main evaluation (Figure 4) and the MorphoDynamX labels from the separate boundary review, scoring each set before manual editing. Ref. and Pred. count the included reference and predicted objects. True positives (TP) are matched pairs. False positives (FP) are unmatched predictions, and false negatives (FN) are unmatched references. A match requires a full-object intersection over union (IoU) ≥ 0.5. Region with edge cells retains acquisition-face reference objects. Region complete refs is the primary restricted comparison. Contracted and expanded boundaries use the same complete-reference rule at −20 and +20 source x-y pixels. F1 is shown to three decimal places.

| Sample | Scoring population | Ref. | Pred. | TP | FP | FN | F1 |
|---|---|---|---|---|---|---|---|
| **Benchmark segmentations** (Figure 4) |  |  |  |  |  |  |  |
| N_441 | Whole image | 1,124 | 1,805 | 1,046 | 759 | 78 | 0.714 |
| N_441 | Region with edge cells | 1,090 | 1,204 | 1,035 | 169 | 55 | 0.902 |
| N_441 | Region complete refs | 1,023 | 1,188 | 982 | 206 | 41 | 0.888 |
| N_441 | Contracted boundary | 1,022 | 1,187 | 981 | 206 | 41 | 0.888 |
| N_441 | Expanded boundary | 1,032 | 1,199 | 984 | 215 | 48 | 0.882 |
| N_522 | Whole image | 1,069 | 1,456 | 1,025 | 431 | 44 | 0.812 |
| N_522 | Region with edge cells | 1,036 | 1,144 | 1,011 | 133 | 25 | 0.928 |
| N_522 | Region complete refs | 1,003 | 1,127 | 981 | 146 | 22 | 0.921 |
| N_522 | Contracted boundary | 1,000 | 1,121 | 978 | 143 | 22 | 0.922 |
| N_522 | Expanded boundary | 1,004 | 1,128 | 982 | 146 | 22 | 0.921 |
| **Segmentations used for boundary review** |  |  |  |  |  |  |  |
| N_441 | Whole image | 1,124 | 1,817 | 1,048 | 769 | 76 | 0.713 |
| N_441 | Region with edge cells | 1,090 | 1,205 | 1,037 | 168 | 53 | 0.904 |
| N_441 | Region complete refs | 1,023 | 1,188 | 984 | 204 | 39 | 0.890 |
| N_441 | Contracted boundary | 1,022 | 1,187 | 983 | 204 | 39 | 0.890 |
| N_441 | Expanded boundary | 1,032 | 1,199 | 986 | 213 | 46 | 0.884 |
| N_522 | Whole image | 1,069 | 1,473 | 1,025 | 448 | 44 | 0.806 |
| N_522 | Region with edge cells | 1,036 | 1,143 | 1,011 | 132 | 25 | 0.928 |
| N_522 | Region complete refs | 1,003 | 1,125 | 981 | 144 | 22 | 0.922 |
| N_522 | Contracted boundary | 1,000 | 1,119 | 978 | 141 | 22 | 0.923 |
| N_522 | Expanded boundary | 1,004 | 1,126 | 982 | 144 | 22 | 0.922 |

